# Regulatory CD8 T cells express CD103 and are governed by the epigenetic reader BRD2 in the human thymus

**DOI:** 10.64898/2026.12.11.773256

**Authors:** Eller Conti, Beatriz Moleirinho, Pedro Rosmaninho, Margarida Paulo-Pedro, Alexandre A. S. F. Raposo, Afonso R. M. Almeida, Ana E. Sousa

## Abstract

Regulatory CD8 T cells (CD8 Tregs) are relevant players in transplantation, autoimmunity and persistent infections. A population of CD8 single-positive (CD8SP, CD8+CD4neg) thymocytes expressing FOXP3+, the hallmark transcription factor of the regulatory lineage, is consistently found in the human thymus, although their development remains poorly investigated. Our comprehensive phenotypic analysis supported a trajectory of CD8 Treg differentiation from the double-positive (DP, CD4+CD8+) stage, best identified by the expression of CD103, an E-cadherin ligand. Additionally, by exploring the distinct chromatin landscape of CD8 Tregs defined by ATAC-seq and focusing on the regions of open chromatin uniquely shared by DP and CD8SP Tregs, we revealed BRD2 as the main target of transcription factor binding. The inhibition of this epigenetic reader led to the loss of FOXP3+ CD8SP and DP Tregs without significant impact on FOXP3+ CD4SP Tregs and conventional thymocytes. Overall, CD103 and the transcription organizer BRD2 represent novel paths to explore the therapeutic potential of human CD8 Tregs.

**Summary:** Human regulatory CD8 T cells have emerged as powerful suppressors with therapeutic potential. This study uncovers the E-cadherin ligand CD103 and the epigenetic reader BRD2 as main determinants of FOXP3+ regulatory CD8 T cell differentiation in the human thymus.

## INTRODUCTION

Regulatory T cells (Treg) are essential for immune homeostasis, suppressing responses against self-antigens and innocuous non-self-antigens, limiting immunopathology, and promoting tissue repair. Among the described regulatory populations, the expression of the transcription factor FOXP3 defines the best-characterized and most potent Treg lineage (Hori et al., 2003; Brunkow et al., 2001), whose importance is underscored by the severe autoimmune manifestations resulting from FOXP3 deficiency, the IPEX syndrome (Bennett et al., 2001; Brunkow et al., 2001).

While most studies have focused on FOXP3+ CD4 Tregs, FOXP3+ CD8 Tregs are well recognized as a distinct regulatory population endowed with potent and sustained suppressive activity (Luo et al., 2025; Bézie et al., 2026; Liston and Aloulou, 2022). The fundamental differences in antigen recognition suggests that CD8 Tregs may access a wider range of self- and allo-antigens than CD4 Tregs and may therefore play specialized roles in regulating cytotoxic immune responses and maintaining tissue tolerance (Picarda et al., 2014). Particularly notable is their role in controlling graft-versus-host disease (GVHD) following hematopoietic stem cell transplantation, where the adoptive transfer of CD8 Tregs has been shown to restrain pathogenic donor immune responses while preserving beneficial graft-versus-leukemia activity (Beres et al., 2012; Robb et al., 2012; Zheng et al., 2013; Heinrichs et al., 2016; Iamsawat et al., 2018). Similarly, CD8 Tregs have been implicated in tolerance to organ transplantation, as illustrated by skin allographs (Lerret et al., 2012). CD8 Tregs may acquire a follicular phenotype (Fernandes et al., 2026) and interact closely with B cells (Whyte et al., 2022), supporting the modulation of germinal center responses alongside follicular CD4 Tregs, and promoting humoral immune tolerance (Kim et al., 2010; Mishra et al., 2021). In addition, CD8 Tregs have been reported in multiple tumours, as illustrated by colorectal cancer (Chaput et al., 2009), with putative roles in the response to checkpoint inhibitors in cervical cancer (Chaput et al., 2009). Regarding autoimmune diseases, CD8 Tregs have been particularly implicated in multiple sclerosis and in the modulation of neuroinflammation (Correale and Villa, 2010).

Hence, despite their low frequency (Churlaud et al., 2015), CD8 Tregs have emerged as important regulators of immune responses in autoimmunity, transplantation, tumours and persistent infections, with demonstrated potential for adoptive cell therapies (Luo et al., 2025). Notwithstanding this, CD8 Treg developmental origin, phenotypic identity, and molecular regulation remain incompletely understood, particularly in humans (Liston and Aloulou, 2022; Luo et al., 2025). We and others have identified FOXP3+ CD8 T cells in the human thymus, supporting that naturally occurring CD8 Tregs are generated during thymic development (Nunes-Cabaço et al., 2011; Moleirinho et al., 2025; Junginger et al., 2026; Yayon et al., 2024; Maggi et al., 2005; Cosmi et al., 2003; Caramalho et al., 2015). Nevertheless, a comprehensive characterization of their phenotype and the epigenetic mechanisms governing their stability is still lacking. To address this gap, we combined high-dimensional spectral flow cytometry and ATAC-seq analysis to define the phenotypic and chromatin landscape of human thymic FOXP3+ CD8 Tregs. Our data identify CD103 as a distinctive marker of this population and reveal the epigenetic reader BRD2 as a key contributor to the maintenance of the FOXP3+ CD8 Treg program in the human thymus.

## RESULTS and DISCUSSION

### Profiling Human FOXP3-expressing CD8 Thymocytes

We and others have reported the expression of the integrin CD103 in CD8 Tregs (Nunes-Cabaço et al., 2011; Churlaud et al., 2015; Luo et al., 2025), prompting us to comprehensively investigate human CD103+ thymocytes. FOXP3+ CD8 single-positive (CD8SP, CD8+CD4neg) expressing high levels of CD103 were observed in all the human thymuses studied (Fig. 1A). CD103 was mostly expressed in CD3high thymocytes, although more immature CD103+ thymocytes were also found (Fig. 1A-1C). The unsupervised analysis of gated total CD103+ thymocytes (as shown in Fig.1A) revealed CD103 expression along T cell development including in CD1a+Ki67+CD3negCD69neg thymocytes (cluster 1) and that the majority of CD103+ thymocytes were CD8SP (Fig. 1B and 1C, see also Fig S1A). Notably, regarding FOXP3+CD103+ thymocytes, cluster 4, containing double-positive (DP, CD4+CD8+) thymocytes, likely gave rise to two small CD4SP clusters (clusters 12 and 13) and a larger CD8SP Treg cluster (cluster 9) with the brightest CD103 expression, as shown in Fig. 1B and 1C (see also Fig S1A). We next asked whether thymic CD8SP Tregs express cytotoxic markers. The analysis, focused on gated CD8SP, revealed no expression of perforin, granzymes A, B and K, as well as of CD39, CD73 and PD-1 in CD8SP Tregs (cluster 17; Fig. 1E, see also Fig S1B). The data generated with these additional thymuses confirmed that the brightest CD103 expression was found in FOXP3bright CD8SP Tregs (cluster 17; Fig.1D). We found a few small non-Treg clusters expressing high levels of CD103, which in these cases paralleled the upregulation of activation and cytotoxic markers (clusters 14-16, Fig. 1E, see also Fig S1B). To further decipher the expression of CD103 along Treg development, we designed spectral panels enriched for Treg markers and analysed additional thymuses, gating in total FOXP3+ and/or CD25+ to account for possible early precursors gaining these markers on a different order (Moleirinho et al., 2025; Santamaria et al., 2021). The unsupervised analysis further supported differentiation from DP immature thymocytes with CD8SP Tregs expressing CTLA-4, Ikaros, Helios, CD27, and the expected low levels of ThPOK and comparatively higher levels of RUNX3 (Fig. 2A, see also Fig. S2). Interestingly, the CD8SP clusters expressed relatively higher levels of CD31 and Bcl-2 in parallel with reduced CD28 (Fig. 2A, see also Fig. S2). The lack of CD28 expression in the absence of exhausted markers have been associated with regulatory CD8 T cell differentiation (Vuddamalay and Van Meerwijk, 2017). Remarkably, CD103+ CD8SP (clusters 17-19, Fig. S2) did not express CXCR3, and CD95 markers associated with recirculating Tregs from the periphery to the thymus, which were found in a small CD8SP cluster lacking CD103 (cluster 16, Fig. S2) and in the likely recirculating CD4SP Tregs (cluster 11, Fig. S2). The brightest CD103 expression was again found in CD8SP, and a close examination of marker expression supports its decline as the thymocytes mature with the parallel loss of CD45RO and gain of CD45RA and CCR7 expression (Fig. 2A, see also Fig. S2). In agreement, we found FOXP3+ CD8 T cells in the blood collected concomitantly to the thymus samples from all these subjects, which featured largely a naïve phenotype with variable levels of CD103 (Fig. 2B). Therefore, it is plausible that mature FOXP3+ CD8 Tregs exit the thymus already as CD103low/neg and that CD103 may be further downregulated in the periphery as cells enter the quiescent naïve compartment. Future studies should address whether these cells upregulate CD103 upon TCR or cytokine stimulation and if this expression contributes to guide their homing in the periphery.

**Figure 1.**
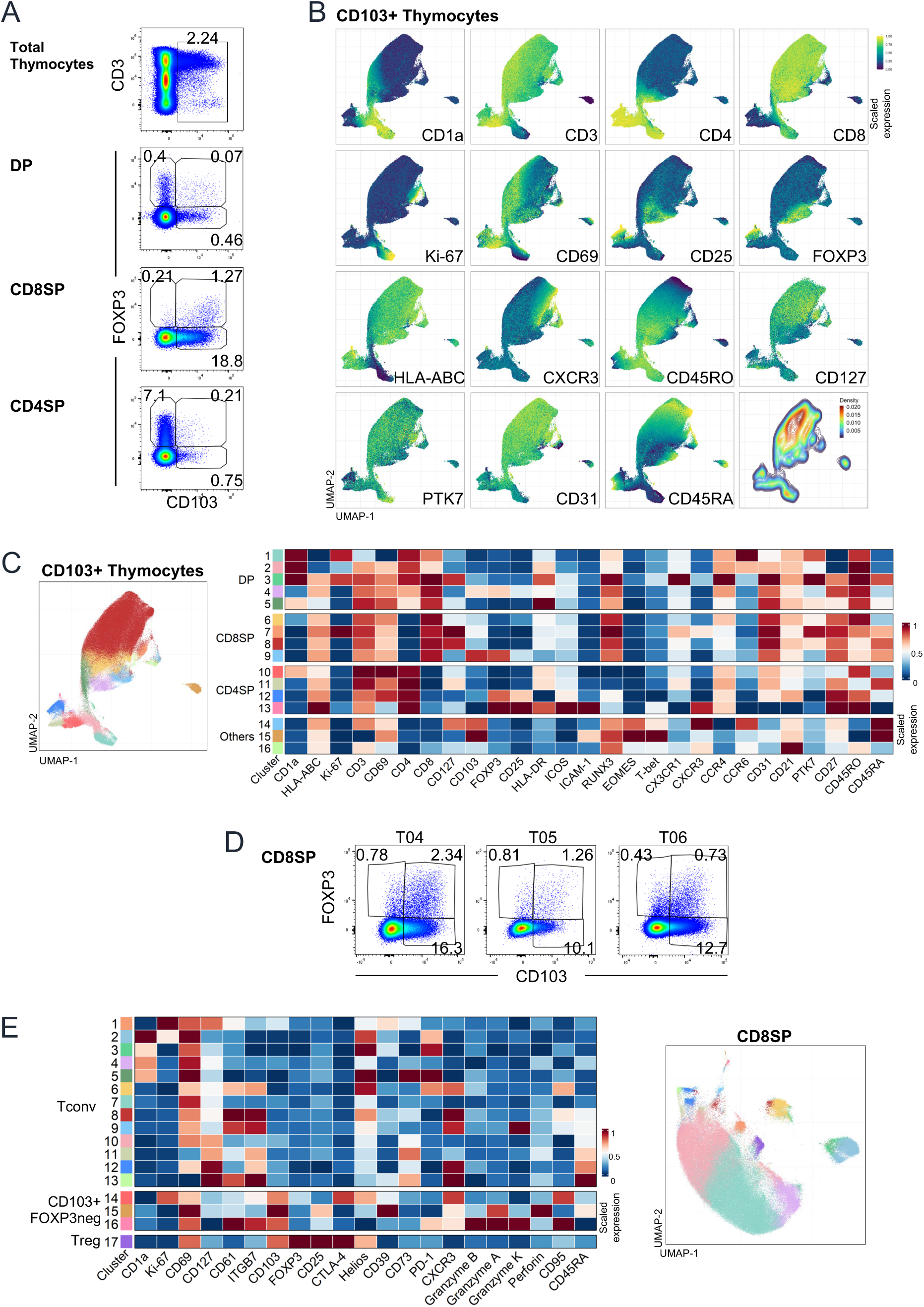
CD103+ cells in the human thymus. **A.** Illustrative dot-plots showing CD103 staining against CD3 in live thymocytes and the gate used for the unsupervised analysis of total CD103+ cells (*top*), as well as CD103 staining against FOXP3 within DP, CD8SP, and CD4SP (thymus T02; *bottom*). **B.** UMAPs of total CD103+ thymocytes from staining panels A and B merged (thymuses T01-T03), generated using the shared backbone markers; plots show scaled expression levels of the indicated markers (blue to yellow) and cell density (blue to red; *bottom right*). **C.** Clustering analysis of total CD103+ thymocytes with UMAP showing the clusters projection (*left*) and the heatmap of the mean expression levels of all markers from the two panels (*right,* clusters grouped and annotated to facilitate interpretation). **D.** Dot-plots showing the expression levels of CD103 and FOXP3 within human CD8SP in the indicated thymuses. **E** Clustering analysis of CD8SP; with heatmap showing the mean expression levels of all markers (*left;* clusters grouped and annotated to facilitate interpretation) and UMAP with the clusters projection (*right*). (See also Fig. S1)

**Figure 2.**
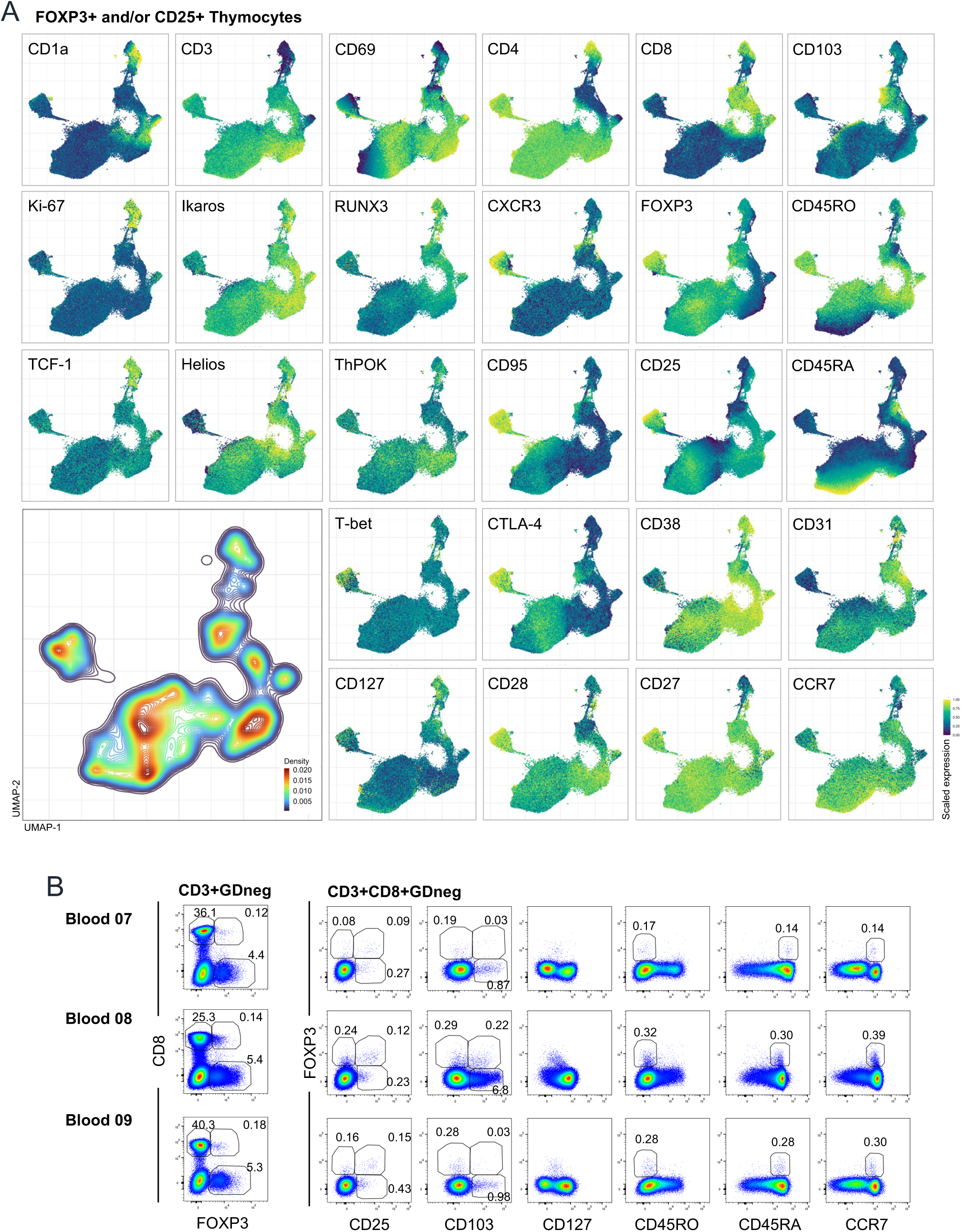
Regulatory CD8 T cell differentiation in the human thymus and phenotype of their blood counterparts. **A.** UMAPs of FOXP3+ and/or CD25+ thymocytes (thymuses T07-T09), generated using the shared backbone markers of staining panels D and E; plots show scaled expression levels of the indicated markers (blue to yellow) and cell density (blue to red; *bottom left*). **B.** Dot-plots of manual flow cytometry analysis of peripheral blood samples collected concurrently, showing FOXP3 against CD8 expression within circulating CD3+TCRγδneg T cells (*left*), and against the indicated markers within circulating CD8+ T cells; numbers indicate the percentages within the corresponding gates. (See also Fig. S2)

Overall, we showed that the differentiation of FOXP3+ CD8 Tregs in the human thymus was linked to bona-fide Treg markers in the absence of cytotoxic molecules, CXCR3 or the check-point inhibitors CD39 and CD73 expression and was best defined by high levels of CD103 expression since the DP stage that declined with maturation before exit.

### The Chromatin Landscape of Regulatory CD8 T cells in the Human Thymus

Next, we investigated the transcription regulation of *ITGAE*, the gene encoding CD103, by analysing the associated chromatin accessibility. Bulk ATAC-seq datasets were generated from human thymic T-cell subsets purified from paediatric donors (Table S1): DP Treg, CD8SP Treg, CD8SP Tconv, CD4SP Treg and CD4SP Tconv, as previously described (Raposo et al., 2024) and illustrated in Fig. S3A. We found a total of 19 Regions of Open Chromatin (ROCs) within the *ITGAE* locus for these cell subsets, of which several were present in both DP and CD8SP Tregs (Fig. 3A, Supporting Data File S1). The unique landscape of ROCs featured by CD8SPTregs became clearer when we used Principal Component Analysis (PCA) of normalized accessibility values to analyse the universe of 297,397 ROCs (Supporting Data File S2). The first principal component, PC1, showed clear segregation of the CD8SP Treg samples from the remaining thymocyte populations (Fig. 3B), indicating a distinct global chromatin accessibility profile for CD8SP Tregs.

**Figure 3.**
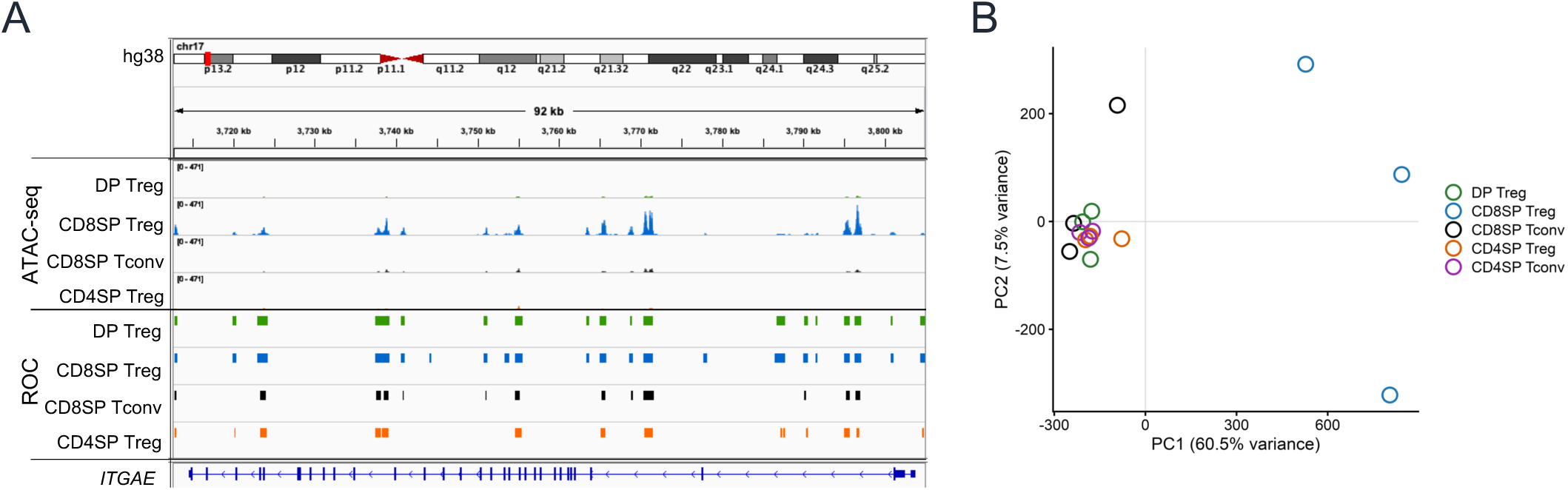
The Chromatin Landscape of human thymic regulatory CD8 T cells. **A.** Visualization of overlaid ATAC-seq signal pile-up tracks at the *ITGAE* locus, encoding CD103, and the corresponding regions of open chromatin (ROCs): DP Treg (green), CD8SP Treg (blue), CD8SP Tconv (black) and CD4SP Treg (orange); each ATAC-seq track shows the overlay of three replicates, while each ROC track displays the merged coordinates of the three replicate ROCs. **B.** Principal component analysis (PCA) of all ROCs identified in the ATAC-seq data; open circles represent cell-type samples from individual replicates, numbered T10–T12 for DP and CD8SP populations and T13–T15 for CD4SP populations. (See also Fig. S3A and S3B)

Then, as a strategy to uncover the chromatin accessibility landscape governing CD8SP Treg identity, we identified ROCs present in DP Tregs that are most likely to contribute to CD8SP Treg identity upon a DP-stage priming. To do this, we calculated Differential Chromatin Accessibility (DCA) for all ROCs in datasets representing the Treg lineage (Raposo et al., 2024, 2026). Regions showing preserved or increased accessibility in CD8SP Tregs relative to DP Tregs were retained, yielding 97,862 ROCs, which were selected for the CD8SP Treg-associated ROC-workflow analysis as depicted in Fig. 4A. Specificity to CD8SP Treg relative to CD4SP Treg and CD8SP Tconv was then imposed by excluding ROCs detected in these two datasets with any overlap in genomic location, reducing the candidate set to 48,680 ROCs. Next, we retained only the ROCs associated to genes with reported expression in CD8SP Treg using the publicly available human thymic single-cell RNA-seq (scRNA-seq) atlas (Yayon et al., 2024). This dataset was selected because it provides a high-resolution reference of human thymocyte development and includes an explicitly ‘annotated SP_Treg_CD8 population’ (GSE271304). This population represents the closest annotated transcriptional counterpart in the atlas to the experimentally sorted CD8SP Treg population analysed here (CD8+CD25+CD127low) and was therefore used as the external expression reference. This yielded 1,266 CD8SP Treg-specific ROCs annotated to 307 target genes expressed in the SP_Treg_CD8 scRNA-seq reference population (Fig. 4A, Supporting Data File S3). These ROCs were subsequently restricted to gene promoter regions to prioritise regulatory elements that could be more confidently linked to putative target genes, thereby facilitating downstream analyses and providing a directly annotatable framework for inferring candidate TF-gene regulatory relationships (Fig. 4A). Importantly, when we classified the ROCs according to the associated main genomic feature promoter-proximal (overlapping an operational window extending from −1 kb to +100 bp relative to the nearest transcription start site - TSS); gene-body associated (overlapping the corresponding annotated transcript outside this promoter window); or as distal/intergenic otherwise, the relative distributions were broadly comparable across the five thymocyte populations (Fig. S3B, Supporting Data File S1). Thus, and although distal regulatory elements may also contribute to lineage identity (Kim et al., 2005), we pursued our analysis restricted to the promoter regions to investigate the governance of CD8SP Tregs.

**Figure 4.**
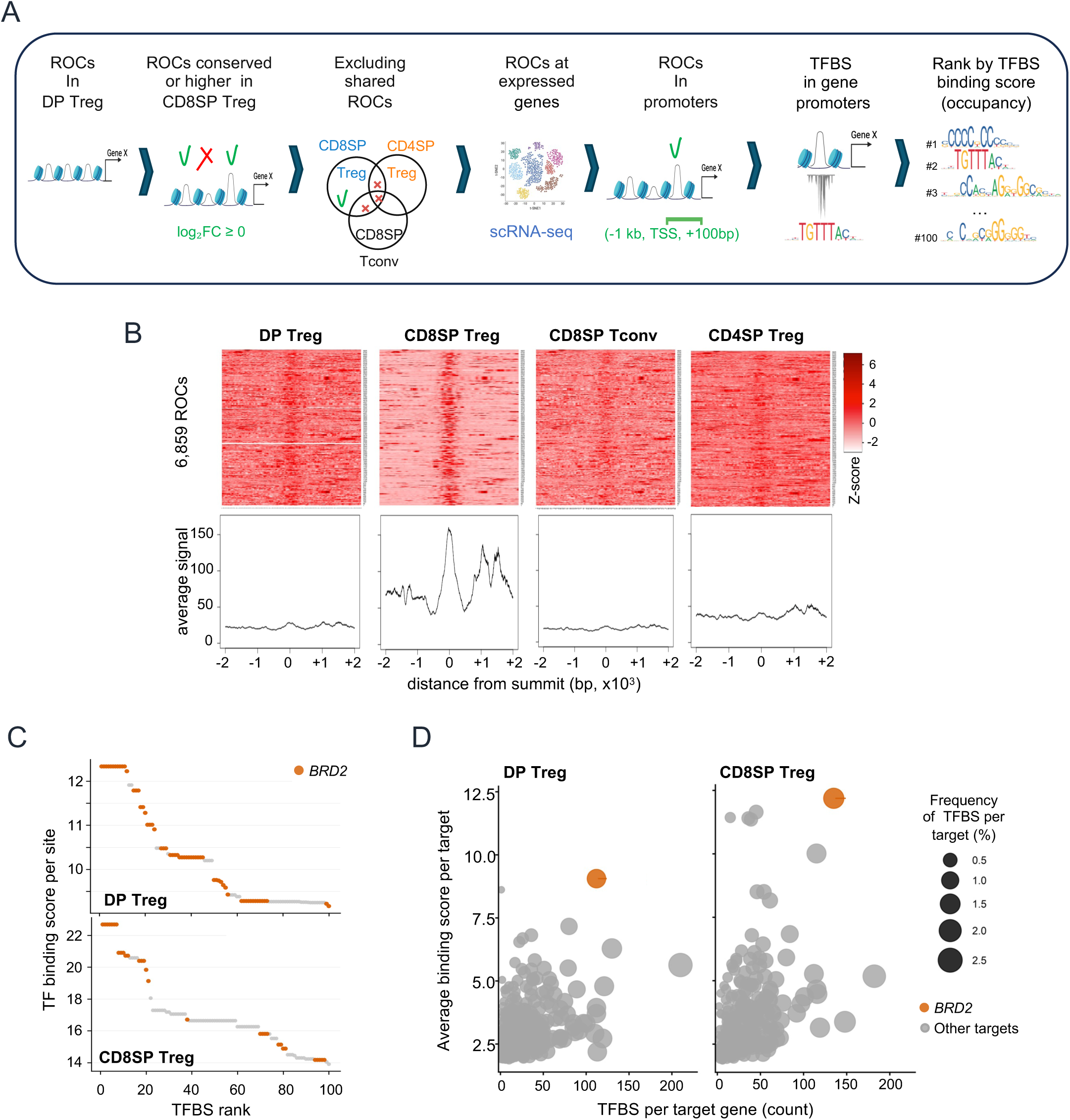
The Chromatin Landscape of human thymic regulatory CD8 T cells. **A.** Schematic overview of the stepwise filtering strategy used to identify ROCs ascribed to the promoters of genes expressed in human thymic CD8 Tregs. **B.** Heatmaps showing ATAC-seq signal in DP Tregs, CD8SP Tregs, CD8SP Tconv and CD4SP Tregs (*top*), centered on CD8SP Treg-associated summits and normalized across the ±2 kb window (Z-score); the corresponding average ATAC-seq signal profiles over the same coordinates are shown below. **C.** Inferred transcription factor binding sites (TFBS) within promoters of genes expressed in CD8SP Tregs; graphs show the rank of the 100 highest TOBIAS TF binding score for DP Treg (*top*) and CD8SP Treg (*bottom*); TFBS targeting BRD2 are highlighted in orange. **D.** Comparison of TF binding score against number of TFBS for the top 100 highest-scoring events in DP Tregs (*left*) and CD8SP Tregs (*right*); each bubble represents a target gene, plotted by number of assigned TFBS-gene events against the mean TF binding score; bubble size indicates the gene share of all TFBS-gene events; BRD2 ranked first by mean TF binding score in both populations and is highlighted in orange. (See also Fig. S3C and S3D)

To verify that the selected promoter ROCs reflected a CD8SP Treg-specific accessibility profile, we examined ATAC-seq signal across the 1,266 peaks using genomation-based heatmaps and aggregate accessibility profiles. For each cell type, ATAC-seq signal was plotted across a ±2 kb window centred on the summit of each selected promoter peak. The heatmaps display accessibility at individual regions, whereas the aggregate profiles represent the mean ATAC-seq signal across all selected regions as a function of distance from the peak summit (Fig. 4B). The selected promoter peak summits concentrated the strongest ATAC-seq signal in CD8SP Tregs. In contrast, accessibility across the same regions was markedly reduced in CD8SP Tconv and remained low in CD4SP Tregs. DP Tregs retained weaker but detectable summit-centred accessibility, consistent with the developmental logic of the selection strategy. Thus, the heatmaps and aggregate accessibility profiles supported the idea that a subset of the CD8SP Treg promoter-accessible landscape is already primed at the DP stage but becomes most strongly accessible in the CD8SP regulatory state (Fig. 4B).

We next asked which transcription factors were predicted to occupy the selected ROCs in CD8SP Tregs and whether the inferred regulatory architecture differed between DP Tregs and CD8SP Tregs. Digital Genomic Footprinting (DGF) was performed with TOBIAS (Bentsen et al., 2020), which uses ATAC-seq signal to quantify local occupancy, detect transcription factor binding sites (TFBS) and identify corresponding sequence motifs from consensus motif databases (Fig. 4A, Supporting Data File S3). The 5,036 TFBS in CD8SP Tregs and 3,684 TFBS in DP Tregs were ranked by binding score (Fig. 4C, Supporting Data File S3). The top 100 TFBS were used as a high-score visualisation window rather than as an independently defined biological class (Fig. 4C, Supporting Data File S3). To define candidate target genes using a reproducible target-level criterion, genes were ranked calculating the mean binding score of all TFBS targeting each gene in DP Treg and CD8SP Treg (Fig. S3C, Supporting Data File S3, with expression levels). *BRD2* showed the strongest target-level footprinting profile (Fig. 4C and 4D, Supporting Data File S3). *BRD2* is a member of the BET family (Wang et al., 2021), showing sustained expression levels in CD8SP and, particularly, DP datasets (Fig. S3D) from the human thymus atlas (Yayon et al., 2024). BRD2 is a chromatin reader: its bromodomains bind to acetylated lysines that mark active chromatin, acting as a scaffold recruiting transcriptional machinery and chromatin remodellers (Zheng et al., 2026; Xie et al., 2022). It has been implicated in the regulation of cell proliferation and differentiation (Wang et al., 2021), being relevant for Th17 differentiation (Mele et al., 2013) and inflammatory cytokine output (Bandukwala et al., 2012). *BRD2* is targeted by some of the 100 highest-scoring TFBS (Fig. 4C), with 31 TFBS in CD8SP Tregs and 61 TFBS in DP Tregs (Supplementary Data File S3). In total, *BRD2* was targeted by 135 TFBS in CD8SP Tregs and 112 in DP Tregs, with consensus motifs matching several Krüppel-like factors (KLFs) and specificity protein (Sp) family of transcription factors; MAZ; IKZF2; CTCF; and STAT3 - but not FOXP3 or RUNX3, key transcription factors for Treg and CD8 T cell differentiation, respectively (Supporting Data File S3). Previous studies have shown that BRD2 is associated with the chromatin insulator CTCF and binds the transcription factor STAT3 in an acetylation-sensitive manner (Cheung et al., 2017; Hsu et al., 2017). Importantly, *BRD2* ranked first by mean binding score in both populations, with 12.19 in CD8SP Tregs and 9.06 in DP Tregs (Fig. 4C and 4D). We thus selected *BRD2* as the strongest target emerging from the footprinting quantification, and best candidate for its subsequent expression-context analysis and experimental investigation.

Altogether, we uncovered a CD8SP Treg-associated chromatin-accessibility programme, already shared at the DP Treg stage, and BRD2 emerged through digital genomic footprinting analysis as a key chromatin organizer for human thymic CD8 Tregs.

### BRD2 Distinctly Modulates Human CD8 Regulatory Cells

We then asked whether the inhibition of BRD2 impacts on CD8SP Tregs, using freshly isolated total thymocytes from additional human thymuses as depicted in Fig. 5A. We observed a significant dose-dependent loss of CD8SP Tregs upon 4 days culture (Fig. 5B). DP Tregs showed the same trend, but no changes were found in CD4SP Tregs (Fig. 5B). Notably, there was no impact within CD3+ thymocytes on the relative proportions of total DP, CD4SP, CD8SP (Fig. S3E and S3F). The analysis of total putative Tregs, meaning FOXP3+ and/or CD25+, in CD8SP Tregs showed that the loss was restricted to FOXP3+CD25+ Tregs (Fig. 5B and S3G). Nevertheless, the proportion of CD103+ cells was maintained within this population (Fig. 5C), and the intensity of CD103 expression was preserved (Fig. 5D). These findings contrasted with the decline of CD103 levels found in FOXP3+CD25+ DP Tregs (Fig. 5C and 5D), supporting a dose-dependent impact of the BRD2 inhibitors at Treg commitment at the DP stage. This earlier impact was further supported by the significant alterations on the relative proportion of FOXP3+ only and CD25+ only DP Tregs (Fig. S3G).

**Figure 5.**
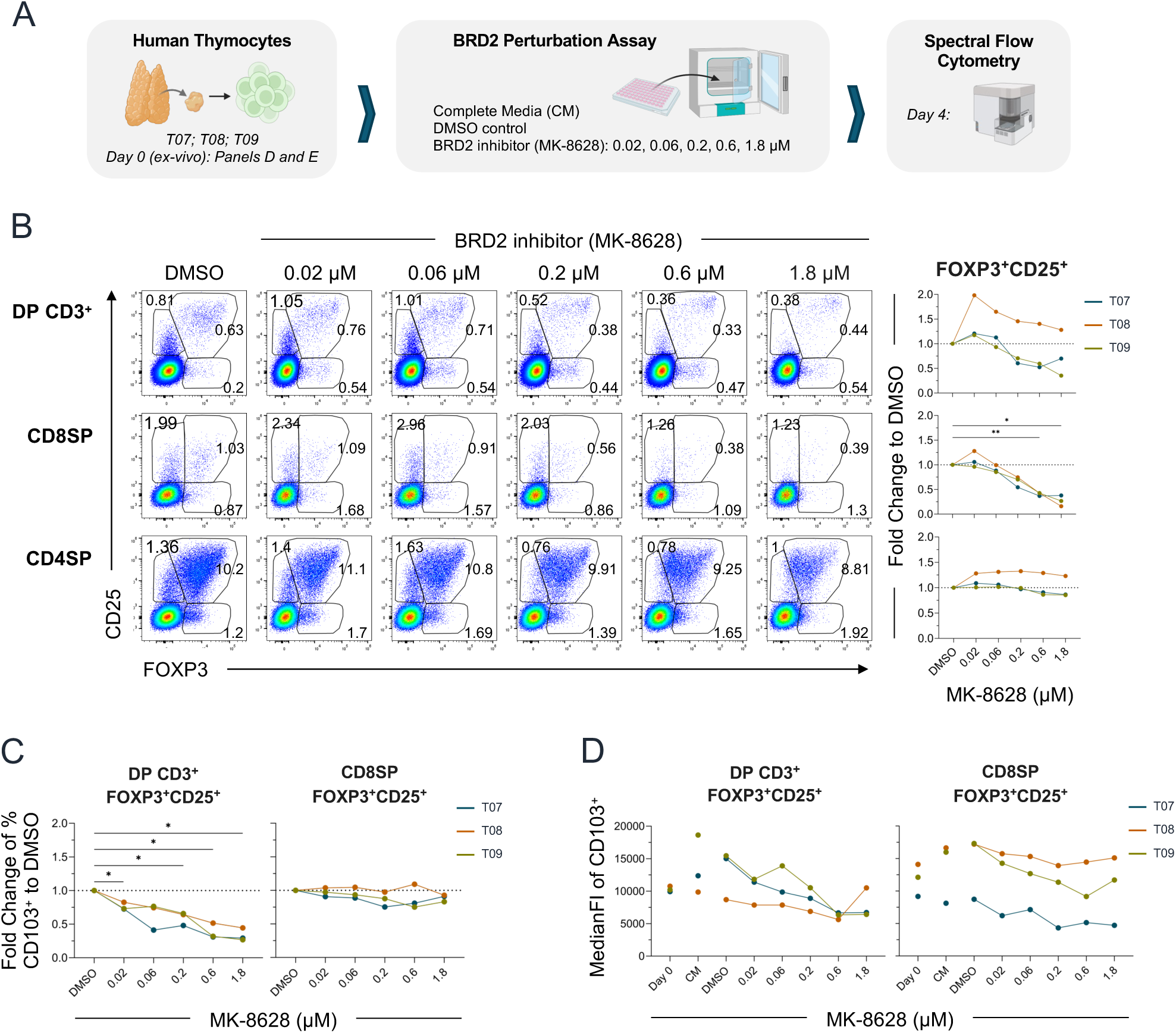
Impact of BRD2 inhibition on human thymic regulatory CD8 T cells. **A.** Schematic overview of the experimental approach. **B.** Illustrative dot-plots (thymus T07) of the manual flow cytometry analysis of FOXP3 and CD25 expression within DP CD3+ (*top*), CD8SP (*middle*) and CD4SP (*bottom*) thymocytes upon 4-days culture in the presence of the vehicle DMSO or increasing concentrations of the BRD2 inhibitor, MK-8628; graphs on the *left* show the fold changes related to DMSO of the frequency of FOXP3+CD25+ within the respective population in culture with increasing concentrations of the BRD2 in thymuses T07-T09. **C.** Graphs show the fold changes related to DMSO of the frequency of CD103+ cells within FOXP3+CD25+ DP (*left*) and CD8SP (*right*) upon 4-day culture with increasing concentrations of the BRD2 inhibitor (thymuses T07-T09). **D.** Graphs show the median fluorescence intensity (MedianFI) of CD103 within CD103+FOXP3+CD25+ gated cells in DP (*left*) and CD8SP (*right*) *ex vivo* (day 0), and after 4-days culture in the presence of complete medium (CM), the vehicle DMSO, and increasing concentrations of the BRD2 (thymuses T07-T09). Each line color relates to one thymic donor as indicated. Paired comparisons were performed using one-way ANOVA followed by Dunnett’s multiple-comparison correction; significant values are shown as * *P* <0.05, ** *P* <0.01. (See also Fig. S3D-G)

We selected the BRD2 inhibitor that was used to reveal its role in the Th17 differentiation (Cheung et al., 2017). This well-characterized BRD2 inhibitor, MK-8628 (Birabresib/OTX015), is a broader BET inhibitor, analogue of the reference molecule JQ1 (Filippakopoulos et al., 2010). Other BET molecules, namely BRD3, BRD4 and BFDT are also expressed in the human thymuses although relatively less than BRD2 in DP and CD8SP Tregs (Fig. S3D). Therefore, future studies should disentangle a possible contribution of BRD4 using BRD2 specific inhibitors (Zheng et al., 2026) or the independent silencing of these molecules, in parallel with their impact on the transcriptome of developing CD8 Tregs in the human thymus.

The translational potential of pharmacological BRD2 inhibition has been investigated in many clinical contexts where CD8 Tregs have been shown to play a role, like solid tumours, neuroinflammation, autoimmunity and persistent infections (Wang et al., 2021). Our findings placing BRD2 in the governance of thymic CD8 Treg development have implications for the therapeutic development of BET inhibitors and may represent a strategy to harness CD8 Tregs.

### Limitations of the experimental approaches

Our study was naturally constrained to access to thymic tissue and, therefore, was based on thymuses obtained during routine paediatric reconstructive cardiac surgery. Nevertheless, we previously showed the preservation of CD8SP Tregs in the residual thymic tissue collected during cardio-thoracic surgery in elderly adults (Moleirinho et al., 2025). The rarity of DP and CD8SP Tregs precluded using the same samples for bulk RNA-seq in parallel with ATAC-seq data, like we have previously done for CD4SP Tregs (Raposo et al., 2024), though we relied on the CD8SP Treg dataset from the human thymus atlas (Yayon et al., 2024). Future studies should address whether the expression of CD103 contributes to guide the thymocyte traffic and promote unique interactions with E-cadherin in thymic epithelial cells, likely contributing to shape the TCR repertoire of CD8 Tregs. Even though spatial transcriptomics of the human thymus identified CD8SP Tregs (Yayon et al., 2024), it is difficult to map the CD103+ Treg development with the current methodology cell resolution. Although analysis of the TCR repertoire of CD8SP Tregs and potential clonotype sharing with DP Tregs was beyond the scope of this study, our findings stress its relevance, and our detailed immunophenotype data may help the design of enrichment strategies for these rare populations, thereby enabling such analyses in future studies.

## Conclusions

Overall, we profiled human thymically committed CD8 Tregs and identified the expression of the integrin CD103 as a hallmark of Tregs committed to the CD8 lineage, which may impact on their thymic selection and facilitate the migration to peripheral tissues. We reported the distinct chromatin landscape of CD8 Tregs in the human thymus, a resource particularly useful to inform strategies to empower their potential for adoptive cell therapies. The exploration of the transcription factor binding scores allowed us to identify BRD2 as a key target for the differentiation from DP to CD8SP Tregs, and maintenance of CD8SP Tregs, revealing a central role for this epigenetic reader in the transcriptional regulation of human CD8 Tregs. These findings on the biology of human CD8 Tregs, may harness their increasingly recognized relevance as powerful modulators of immune responses and tissue repair in wide clinical settings.

## MATERIALS AND METHODS

### Human Samples

Thymic samples were obtained during paediatric reconstructive cardiac surgery, using tissue that would be otherwise discarded (Table S1). Children with evidence of immunodeficiency, syndromic diseases and age below 1 month old were excluded. The thymic samples were collected consecutively, and the paired blood samples collected at the day of the surgery. All participants or their legal representatives provided written informed consent. The study was approved by the ethical boards of the Lisbon Academic Medical Center, and of the Hospital de Santa Cruz, Unidade Local de Saude Lisboa Ocidental, Carnaxide, Portugal.

### Sample Processing, Flow Cytometry Staining and Cell Sorting

Thymocytes and Peripheral Blood Mononuclear Cells (PBMCs) were isolated by Ficoll-Paque^TM^ Plus (Cytiva) from cell suspensions obtained by manual dispersion of freshly collected thymic tissue and paired blood samples, respectively, and immediately stained for flow cytometry analysis using different antibody panels (Panels A-E; Tables S2-4). Panels A and B (Table S2), as well as panels D and E (Table S4), were designed to share a common backbone defined from markers stained with the same antibody clone conjugated to the same fluorochrome across panels, as previously described (Moleirinho et al., 2025). Staining was performed as previously described (Moleirinho et al., 2025). Briefly, cells were incubated with surface-antibody mixtures for 25 min at room temperature in the dark, washed, fixed and permeabilised using the eBioscience™ Foxp3/Transcription Factor Staining Buffer Set (eBioscience) followed by intracellular staining with the antibodies in permeabilization buffer for 30 min. After a final wash, samples were immediately acquired using a three-laser Cytek Aurora spectral flow cytometer using SpectroFlo software (v3.2.1; Cytek Biosciences). Matched peripheral blood samples were available from donors T07-T09, and the isolated PBMCs were stained using the flow cytometry panels applied to the matched thymic samples (Table S1). Thymocytes were sort-purified for ATAC-seq to obtain DP Treg, and mature CD8SP Treg, CD8SP Tconv, CD4SP Treg and CD4SP Tconv, based on the surface expression of CD4, CD8, CD27, CD25 and CD127 using a FACS Aria III (BD Biosciences) reaching purities above 95% as previously described (Raposo et al., 2024), and illustrated in Fig. S3A. CD3 was intentionally not stained to avoid possible signalling, and the sorting strategy was validated in parallel through the analysis of CD3 and intracellular FOXP3 staining in a Fortessa flow cytometer (BD Biosciences), as we previously showed (Raposo et al., 2024).

### Manual Flow Cytometry Analysis

All FCS files were unmixed in SpectroFlo software (v3.2.1; Cytek Biosciences) and manually compensated and analysed in SpectroFlo and/or FlowJo (v10.8.1; BD Biosciences). Briefly, thymocytes or PBMCs were defined based on forward and side scatter, doublets were excluded using FSC-A versus FSC-H and SSC-A versus SSC-H parameters, and live cells were gated by live/dead staining. In panels A, B, D, and E, non-thymocyte/T cell populations were excluded by lineage markers (CD11c, CD14, CD16, CD19, CD123) and cells expressing TCRγδ were excluded in all panels. Panels A and B were used here for the analysis of total thymocytes expressing CD103 (Fig. 1A-1C and S1A), Panel C was used for the analysis of CD8SP thymocytes defined as CD4negCD8+CD3+ (Fig. 1D, 1E and S1B, and panels D and E were used for the analysis of putative Tregs defined as FOXP3+ and/or CD25+ within total thymocytes *ex vivo* (Fig. 2A and S2), for the analysis of circulating CD8 Tregs (Fig. 2B) and for the analysis of the impact of BRD2 inhibitors in thymocytes cultures (Fig. 5).

### Unsupervised Flow Cytometry Analysis

Gated populations were exported as FCS files and imported into R (v4.3.3; R Foundation for Statistical Computing) as flowSets (*flowCore*; v2.14.2). Data were transformed using the arcsinh function implemented in *FlowVS* (v1.34.0), followed by automated quality control with *flowAI* (v1.32.0) to detect anomalies in flow rate, signal acquisition and dynamic range. To correct for technical inter-sample variance, data was normalized using fdaNorm (*FlowStats*; v4.14.1). For the subsequent analysis datasets were down sampled to the lowest event count within each dataset, namely for CD8SP (64,685 events; panel C) and for thymic putative Tregs (59,143 events, Panels D and E) or total CD103+ events (173,745 total, panels A and B) were included. Datasets of paired panels (A and B; D and E) were analysed as previously described (Moleirinho et al., 2025), with batch correction with Harmony (*FlowCT* v1.0.0) only required for panel A and B. Uniform Manifold Approximation and Projection (UMAP; *uwot* v0.1.16) was performed using the backbone markers (A and B; D and E), and all markers excluding those used for CD8SP gating for panel C. UMAP parameters, including the number of neighbours and minimum distance, were optimized for each dataset. Marker expression was visualized on the UMAP after scaling values from 0 to 1 (*CATALYST*, v1.26.1 and *ggplot2,* v3.5.1). Cell clustering was performed using FlowSOM (*CATALYST;* v1.26.1) and the optimal cluster number was determined by assessing cluster stability with cluster tree (*clustree*; v0.5.1). For paired panels (A and B; D and E), the SingleCellExperiment (SCE) objects, containing only the backbone-marker information, were exported as R Data Format (RDS) files and merged with FCS files containing complete marker set to allow visualization of all markers within each panel, as previously described (Moleirinho et al., 2025).

### ATAC-seq processing and analysis

ATAC-seq data were generated from additional 3 thymuses and 3 buffy-coats, yielding a minimum of ∼200 million PE50 reads per sample, in a total of 18 libraries (ie, 3 replicates per thymic, naïve, and memory Tregs and Tconvs), with sequencing quality assessed using *FastQC* (v0.12.0) and processed as we previously described (Raposo et al., 2024, 2026). Briefly, reads were aligned to the human reference genome (hg38) using *Bowtie2* (v2.5.4). After processing, each library was used by the peak-caller *MACS2* (v.2.2.9.1) to detect the respective ROCs. A unified set of genomic coordinates was created by merging peaks from all samples to create the reference landscape for the entirety of cell types considered, labelling each ROC with a unique Peak_ID. The original ATAC signal of each cell type was then mapped to the ROCs of the reference landscape using *BAMscale* (v.0.09) to obtain count libraries consistent within the full dataset. These were normalised to sequencing depth in Count Per Million (CPM), excluded of peaks with less than 1 CPM in more than 2 libraries, scaled by Trimmed Mean of M-values (TMM) normalisation and corrected for heterogeneity of samples specific to contrast matrix with weighted scaling based on voom. Differential chromatin accessibility was assessed using limma/edgeR-based linear modelling applied to normalised ATAC-seq peak counts (*limma* v3.66.0; *edgeR* v4.8.2). In this framework, each ROC was treated as the unit of analysis, conceptually analogous to a gene in differential gene-expression analysis. The linear model contained DP Tregs, CD4SP Tregs and CD8SP Tregs, with donor sex included as an additive covariate, and was designed to quantify accessibility differences within the regulatory compartment across the DP-to-single-positive transition. Promoter ROCs were defined as described in the text, from −1 kb to +100 bp relative to the Transcription Start Site, TSS. Data accession: BioStudies <u>E-MTAB-11220</u> for thymic samples and <u>E-MTAB-16827</u> for peripheral CD4 T cell samples.

### Transcription Factor Binding quantification

Characterisation of transcription factor activity followed the protocol that we previously described (Raposo et al., 2024, 2026). Briefly, we used a digital genomic footprinting algorithm, TOBIAS (v0.12.6), to quantify occupancy and identify TFBS. TOBIAS-based footprinting is a direct measure of occupancy distinct from motif enrichment: a bound TF physically protects DNA from tn5 tagmentation, creating a localised signal depression - the footprint - flanked by the elevated accessibility of the surrounding open chromatin. The TOBIAS score quantifies that depression relative to background, and bound *vs* unbound status is called per motif instance: TFBS were classified as “bound” for footprint scores with *p* < 0.01. TFBS consensus motifs were identified by matching to Positional Weight Matrixes (PWM) in the JASPAR Core database (2024 update, selecting 639 motif profiles matching “Homo Sapiens species” + “Latest Version”; v0.99.7).

### BRD2 Inhibition Assay

Freshly isolated total thymocytes from 3 different donors (thymus T07-T09, Table S1) were resuspended at a concentration of 2×10^7^/ml in complete medium (RPMI 1640 supplemented with 10% fetal calf serum, 2 mM L-glutamine, penicillin/streptomycin, all from Gibco, Thermo Fisher Scientific) and recombinant IL-2 (10 U/mL, from Peprotech), and cultured for 4 days in a 96 well plate (2×10⁶ thymocytes per well, U-bottom, Costar) at 37°C in a humidified atmosphere containing 5% CO₂ in medium alone, and with increasing concentrations of the BRD2 inhibitor MK-8628 (birabresib/OTX015, MedChemExpress), at the final concentrations of 1.8, 0.6, 0.2, 0.06 and 0.02 μM, or the vehicle control DMSO (Sigma). At day 4, the two wells assigned to each donor and experimental condition were pooled, and cells were subsequently stained with Panels D and E (Table S4), acquired and analysed as above described. Each inhibitor concentration was compared with the donor-matched DMSO condition, using the highest DMSO concentration (0.018%). An additional condition, without vehicle, was included to account for any effects from the DMSO. To account for a possible impact of BRD2 inhibitors on ThPok expression (Arcuschin et al., 2025) and its possible impact on CD4 expression (Nunes-Cabaço et al., 2022), the analysis was performed in viable lineage-negative CD3+ thymocytes and CD4SP were defined as CD8neg. FOXP3-only, FOXP3+CD25+ and CD25-only cells were defined as mutually exclusive states within DP3+, CD8SP and CD4SP; and their combination analysed as total putative Tregs, with FOXP3negCD25neg cells used as the putative Tconv comparator when indicated.

### Statistical Analyses and Data Visualisation

All quantifications and statistical analyses were performed with R and all charts and graphs were generated using R/Bioconductor packages, with versions listed in Table S5. Specifically, heatmaps were created with *ComplexHeatmap* or *Heatmap.2*, volcano plots with *enhancedVolcano*, upset plots with *UpSetR*, Sankey plots with *networkD3,* and other charts or graphs with the *ggplot2* package. Analysis design diagrams were created with BioRender. For the BRD2 inhibition experiments, statistical analyses were performed using GraphPad Prism (v8.4.3). Comparisons between culture conditions were analysed using paired one-way ANOVA, followed by Dunnett’s multiple-comparison test to compare each treatment condition with the appropriate control. *P* values < 0.05 were considered statistically significant.

## Supporting information

Data file S1. ROCs

Data file S2. ROC counts per sample

Data file S3. CD8SP Treg specific

## Acknowledgments

We thank Miguel Abecasis MD and Rui Anjos MD from Hospital de Santa Cruz / Unidade Local de Saúde Lisboa Ocidental (ULSLO), Instituto Português de Saude e Transplantação (IPST), and all parents and children for the access to thymic tissue and all donors of blood samples; Nicole Martins and Emily Jelagat for the assistance in sample processing; the Flow Cytometry Platform of Gulbenkian Institute for Molecular Medicine for their technical support for cell population isolation.

## Author Contributions

EC, BM, PR, and MPP performed research; EC, BM, AASFR, and ARMA performed data analysis and visualization; BM, AASFR, ARMA and AES curated the results; AES designed and supervised the study; EC and AES wrote the first draft of the manuscript; BM, MPP, AASFR, and ARMA reviewed the manuscript; all authors discussed the results and contributed to the final manuscript.

## Data and Materials Availability

This study did not generate new unique reagents. The datasets supporting the conclusions of this article are available in the following manner: De-identified human ATAC-seq have been deposited at BioStudies/ArrayExpress repository and are publicly available as of the date of publication.

Accession numbers: https://www.ebi.ac.uk/arrayexpress/experiments/E-MTAB-11220; https://www.ebi.ac.uk/biostudies/arrayexpress/studies/E-MTAB-16827.

## Supplementary Figures

**Fig. S1. *Unsupervised* a*nalysis of CD103 expressing thymocytes and CD8SP in the human thymus*. A-B.** UMAPs display the expression levels of the indicated markers (*left*), the relative frequency of all identified clusters (*top right*), and the projection of these clusters on the UMAP for CD103+ gated thymocytes **(A**; thymuses T01-T03; related to Fig. 1A-1C) and CD8SP gated thymocytes **(B**; thymuses T04-T06; related to Fig. 1D and 1E).

**Fig. S2. *Unsupervised analysis of Foxp3+ and/or CD25+ human thymocytes.* A.** UMAPs display the expression levels of the remaining markers not included in Fig. 2A. **B.** Clusters were generated using the backbone markers, shared between the staining panels D and E, and stacked bar plot shows the mean frequency of the distribution of the identified clusters within the thymus samples and the respective panel indicated on the top. **C.** UMAPs showing the projection of the identified clusters. **D.** Heatmap of the mean expression of the markers of the combined analysis of panels D and E within the clusters; clusters were grouped and annotated to facilitate interpretation. (thymuses T07-T09; related to Fig. 2)

**Fig. S3. *ATAC-seq analytical workflow and perturbation assay with BRD2 inhibitor***. **A.** Illustrative gating strategy to isolate DP Treg, CD8SP Treg, and CD8SP Tconv from human thymuses; CD4SP Treg, and CD4SP Tconv were sorted as previously described (Raposo *et al*. 2024). **B.** Stacked bar plot showing the ROC distribution in each of the ATAC-seq dataset by the main genomic features: proximal-promoter regions (blue), gene body (orange), and intergenic landscape (green); percentage refers to the mean value between 3 replicates of each cell subset; no population-level difference was detected for promoter-proximal, gene-body or distal/intergenic regions by Kruskal–Wallis testing (*P* = 0.598, *P* = 0.463 and *P* = 0.827, respectively); related to Fig. 3B (thymuses T10-T15). **C.** Distribution of binding scores of all predicted TFBS-gene events in DP Tregs (*top*) and CD8SP Tregs (*bottom*); genes shown are the ten highest-ranking DP Treg targets by mean binding score; each dot represents one TFBS-gene event; boxes show the median and interquartile range; whiskers extend to [1.5× IQR]; related to Fig. 4. **D.** Transcriptional levels of the genes included in (**C**) and BET-family genes in the publicly available human thymic single-cell RNA-seq atlas (Yayon et al. 2024; GSE271304); dot size indicates the percentage of cells expressing each gene and colour indicates scaled average expression (blue to red). **E.** Representative gating strategy for the analysis of total thymocytes cultured for 4 days (thymus T07; DMSO vehicle only). **F.** Analysis *ex vivo* (day 0), and after 4-days culture in the presence of complete medium (CM), the vehicle DMSO, and increasing concentrations of the BRD2 inhibitor, MK-8628 of the frequency of CD3+ cells within total thymocytes (*top*) and of the proportion of DP (*middle top*), CD8SP (*middle bottom*) and CD4SP (*bottom*) within CD3+ thymocytes (thymuses T07-T09; related to Fig. 5). **G.** Graphs show the fold changes related to DMSO of the frequency of FOXP3+CD25neg (FOXP3+only; *left*) and of FOXP3negCD25+ (CD25+only; *right*) within DP CD3+ (*top*), CD8SP (*middle*) and CD4SP (*bottom*) at the same cultures/time-points as (**F**). Each line color relates to one thymic donor as indicated. Paired comparisons were performed using one-way ANOVA followed by Dunnett’s multiple-comparison correction; significant values are shown as * *P* <0.05, ** *P* <0.01.

## Supplementary Tables (or combined in Supporting data file 1 if sup tables cannot be uploaded)

Table. S1. Epidemiological data and experimental information of the thymic samples

Table. S2. Antibodies used in flow cytometry for the combined analysis of panel A and B

Table. S3. Antibodies used in panel C for flow cytometry

Table. S4. Antibodies used in flow cytometry for the combined analysis of panel D and E

Table. S5. Software and algorithms used for data analysis

## Supporting Data Files

**Data file S1. *ROCs*** (Regions of Open Chromatin detected in the DP Treg, CD8 Treg, CD8 Tconv, CD4 Treg, and CD4 Tconv subsets, and the standardized ROC gene annotation related to Fig. 4)

**Data file S2. *ROC counts per sample*** (ATAC-seq raw count per sample in each standardized ROC, related to Fig. 4)

**Data file S3. *CD8SP Treg specific*** (ROCs specific to CD8SP Treg, with Transcription Factor Binding Sites for genes expressed in this population and respective binding scores/occupancy, related to Fig. 4)

## REFERENCES

Arcuschin, C.D., K. Kahrizi, R.W. Sayaman, C. DiBenedetto, P.J. Salaberry, R. Pirker, Y. Shen, O. Zakraoui, C. Schwarzer, A. Scapozza, J.A. Caruso, P. Betancur, J.D. Saba, J.-P. Coppé, M.-H. Barcellos-Hoff, D. Kappes, L. Van ‘T Veer, I.E. Schor, and D.P. Muñoz. 2025. Super-enhancer profiling reveals ThPOK/ZBTB7B, a CD4+ cell lineage commitment factor, as a master regulator that restricts breast cancer cells to a luminal non-migratory phenotype. Cell. Mol. Life Sci. 82:397. doi:10.1007/s00018-025-05913-4.

Bandukwala, H.S., J. Gagnon, S. Togher, J.A. Greenbaum, E.D. Lamperti, N.J. Parr, A.M.H. Molesworth, N. Smithers, K. Lee, J. Witherington, D.F. Tough, R.K. Prinjha, B. Peters, and A. Rao. 2012. Selective inhibition of CD4^+^ T-cell cytokine production and autoimmunity by BET protein and c-Myc inhibitors. Proc. Natl. Acad. Sci. U.S.A. 109:14532–14537. doi:10.1073/pnas.1212264109.

Bennett, C.L., J. Christie, F. Ramsdell, M.E. Brunkow, P.J. Ferguson, L. Whitesell, T.E. Kelly, F.T. Saulsbury, P.F. Chance, and H.D. Ochs. 2001. The immune dysregulation, polyendocrinopathy, enteropathy, X-linked syndrome (IPEX) is caused by mutations of FOXP3. Nat Genet. 27:20–21. doi:10.1038/83713.

Bentsen, M., P. Goymann, H. Schultheis, K. Klee, A. Petrova, R. Wiegandt, A. Fust, J. Preussner, C. Kuenne, T. Braun, J. Kim, and M. Looso. 2020. ATAC-seq footprinting unravels kinetics of transcription factor binding during zygotic genome activation. Nat Commun. 11:4267. doi:10.1038/s41467-020-18035-1.

Beres, A.J., D. Haribhai, A.C. Chadwick, P.J. Gonyo, C.B. Williams, and W.R. Drobyski. 2012. CD8+ Foxp3+ Regulatory T Cells Are Induced during Graft-versus-Host Disease and Mitigate Disease Severity. The Journal of Immunology. 189:464–474. doi:10.4049/jimmunol.1200886.

Bézie, S., J. Greig, S. Salle, J. Lasselin, L. Dugast, L. Tesson, C. Sérazin, N. Vimond, I. Anegon, and C. Guillonneau. 2026. Stabilization of Human CD8^+^ Treg in Inflammatory Environments Through FOXP3 Expression. Eur J Immunol. 56:e70140. doi:10.1002/eji.70140.

Brunkow, M.E., E.W. Jeffery, K.A. Hjerrild, B. Paeper, L.B. Clark, S.-A. Yasayko, J.E. Wilkinson, D. Galas, S.F. Ziegler, and F. Ramsdell. 2001. Disruption of a new forkhead/winged-helix protein, scurfin, results in the fatal lymphoproliferative disorder of the scurfy mouse. Nat Genet. 27:68–73. doi:10.1038/83784.

Caramalho, Í., H. Nunes-Cabaço, R.B. Foxall, and A.E. Sousa. 2015. Regulatory T-Cell Development in the Human Thymus. Front Immunol. 6:395. doi:10.3389/fimmu.2015.00395.

Chaput, N., S. Louafi, A. Bardier, F. Charlotte, J.-C. Vaillant, F. Ménégaux, M. Rosenzwajg, F. Lemoine, D. Klatzmann, and J. Taieb. 2009. Identification of CD8^+^ CD25^+^ Foxp3^+^ suppressive T cells in colorectal cancer tissue. Gut. 58:520–529. doi:10.1136/gut.2008.158824.

Cheung, K.L., F. Zhang, A. Jaganathan, R. Sharma, Q. Zhang, T. Konuma, T. Shen, J.-Y. Lee, C. Ren, C.-H. Chen, G. Lu, M.R. Olson, W. Zhang, M.H. Kaplan, D.R. Littman, M.J. Walsh, H. Xiong, L. Zeng, and M.-M. Zhou. 2017. Distinct Roles of Brd2 and Brd4 in Potentiating the Transcriptional Program for Th17 Cell Differentiation. Molecular Cell. 65:1068–1080.e5. doi:10.1016/j.molcel.2016.12.022.

Churlaud, G., F. Pitoiset, F. Jebbawi, R. Lorenzon, B. Bellier, M. Rosenzwajg, and D. Klatzmann. 2015. Human and Mouse CD8+CD25+FOXP3+ Regulatory T Cells at Steady State and during Interleukin-2 Therapy. Front. Immunol. 6. doi:10.3389/fimmu.2015.00171.

Correale, J., and A. Villa. 2010. Role of CD8+ CD25+ Foxp3+ regulatory T cells in multiple sclerosis. Annals of Neurology. 67:625–638. doi:10.1002/ana.21944.

Cosmi, L., F. Liotta, E. Lazzeri, M. Francalanci, R. Angeli, B. Mazzinghi, V. Santarlasci, R. Manetti, V. Vanini, P. Romagnani, E. Maggi, S. Romagnani, and F. Annunziato. 2003. Human CD8+CD25+ thymocytes share phenotypic and functional features with CD4+CD25+ regulatory thymocytes. Blood. 102:4107–4114. doi:10.1182/blood-2003-04-1320.

Fernandes, S.M., G.B. Farias, A.R. Pires, D.F. Santos, A.V. Antão, A. Pires, R. Moura, A. Godinho-Santos, R.T. Marques, A. Mc Gomes, C. Ferreira, H. Nunes-Cabaço, P. Gomes, J. Poças, C. Vasconcelos, R. Badura, and A.E. Sousa. 2026. Lymph node remodelling underlies the attenuated form of HIV/AIDS in people with HIV-2. Journal of Infection. 92:106760. doi:10.1016/j.jinf.2026.106760.

Filippakopoulos, P., J. Qi, S. Picaud, Y. Shen, W.B. Smith, O. Fedorov, E.M. Morse, T. Keates, T.T. Hickman, I. Felletar, M. Philpott, S. Munro, M.R. McKeown, Y. Wang, A.L. Christie, N. West, M.J. Cameron, B. Schwartz, T.D. Heightman, N. La Thangue, C.A. French, O. Wiest, A.L. Kung, S. Knapp, and J.E. Bradner. 2010. Selective inhibition of BET bromodomains. Nature. 468:1067–1073. doi:10.1038/nature09504.

Heinrichs, J., J. Li, H. Nguyen, Y. Wu, D. Bastian, A. Daethanasanmak, M.-H. Sofi, S. Schutt, C. Liu, J. Jin, B. Betts, C. Anasetti, and X.-Z. Yu. 2016. CD8^+^ Tregs promote GVHD prevention and overcome the impaired GVL effect mediated by CD4^+^ Tregs in mice. OncoImmunology. 5:e1146842. doi:10.1080/2162402X.2016.1146842.

Hori, S., T. Nomura, and S. Sakaguchi. 2003. Control of Regulatory T Cell Development by the Transcription Factor *Foxp3*. Science. 299:1057–1061. doi:10.1126/science.1079490.

Hsu, S.C., T.G. Gilgenast, C.R. Bartman, C.R. Edwards, A.J. Stonestrom, P. Huang, D.J. Emerson, P. Evans, M.T. Werner, C.A. Keller, B. Giardine, R.C. Hardison, A. Raj, J.E. Phillips-Cremins, and G.A. Blobel. 2017. The BET Protein BRD2 Cooperates with CTCF to Enforce Transcriptional and Architectural Boundaries. Molecular Cell. 66:102–116.e7. doi:10.1016/j.molcel.2017.02.027.

Iamsawat, S., A. Daenthanasanmak, J.H. Voss, H. Nguyen, D. Bastian, C. Liu, and X.-Z. Yu. 2018. Stabilization of Foxp3 by Targeting JAK2 Enhances Efficacy of CD8 Induced Regulatory T Cells in the Prevention of Graft-versus-Host Disease. The Journal of Immunology. 201:2812–2823. doi:10.4049/jimmunol.1800793.

Junginger, Z.-I., R. Adameck, A.A.S.F. Raposo, P. Rosmaninho, A.E. Sousa, and A.R.M. Almeida. 2026. A Cell-Intrinsic Role for RANK in Regulatory T Cells of the Human Thymus. Eur J Immunol. 56:e70132. doi:10.1002/eji.70132.

Kim, H.-J., B. Verbinnen, X. Tang, L. Lu, and H. Cantor. 2010. Inhibition of follicular T-helper cells by CD8+ regulatory T cells is essential for self tolerance. Nature. 467:328–332. doi:10.1038/nature09370.

Kim, T.H., L.O. Barrera, M. Zheng, C. Qu, M.A. Singer, T.A. Richmond, Y. Wu, R.D. Green, and B. Ren. 2005. A high-resolution map of active promoters in the human genome. Nature. 436:876–880. doi:10.1038/nature03877.

Lerret, N.M., J.L. Houlihan, T. Kheradmand, K.L. Pothoven, Z.J. Zhang, and X. Luo. 2012. Donor-Specific CD8+Foxp3+ T Cells Protect Skin Allografts and Facilitate Induction of Conventional CD4+Foxp3+ Regulatory T Cells. American Journal of Transplantation. 12:2335–2347. doi:10.1111/j.1600-6143.2012.04120.x.

Liston, A., and M. Aloulou. 2022. A fresh look at a neglected regulatory lineage: CD8+Foxp3+ Regulatory T cells. Immunology Letters. 247:22–26. doi:10.1016/j.imlet.2022.05.004.

Luo, S., J.H. Larson, B.R. Blazar, R. Abdi, and J.S. Bromberg. 2025. Foxp3+CD8+ regulatory T cells: bona fide Tregs with cytotoxic function. Trends in Immunology. 46:324–337. doi:10.1016/j.it.2025.02.010.

Maggi, E., L. Cosmi, F. Liotta, P. Romagnani, S. Romagnani, and F. Annunziato. 2005. Thymic regulatory T cells. Autoimmunity Reviews. 4:579–586. doi:10.1016/j.autrev.2005.04.010.

Mele, D.A., A. Salmeron, S. Ghosh, H.-R. Huang, B.M. Bryant, and J.M. Lora. 2013. BET bromodomain inhibition suppresses TH17-mediated pathology. Journal of Experimental Medicine. 210:2181–2190. doi:10.1084/jem.20130376.

Mishra, S., S. Srinivasan, C. Ma, and N. Zhang. 2021. CD8+ Regulatory T Cell – A Mystery to Be Revealed. Front. Immunol. 12:708874. doi:10.3389/fimmu.2021.708874.

Moleirinho, B., M. Paulo-Pedro, N.C. Martins, E. Jelagat, E. Conti, T.R. Velho, M. Abecasis, R. Anjos, A.R.M. Almeida, and A.E. Sousa. 2025. A backbone-based flow cytometry approach to decipher regulatory T cell trajectories in the human thymus. Front. Immunol. 16:1553535. doi:10.3389/fimmu.2025.1553535.

Nunes-Cabaço, H., I. Caramalho, N. Sepúlveda, and A.E. Sousa. 2011. Differentiation of human thymic regulatory T cells at the double positive stage. Eur J Immunol. 41:3604–3614. doi:10.1002/eji.201141614.

Nunes-Cabaço, H., A. Ramalho-Dos-Santos, A.R. Pires, L.R. Martins, J.T. Barata, and A.E. Sousa. 2022. Human CD4 T Cells From Thymus and Cord Blood Are Convertible Into CD8 T Cells by IL-4. Front Immunol. 13:834033. doi:10.3389/fimmu.2022.834033.

Picarda, E., S. Bézie, V. Venturi, K. Echasserieau, E. Mérieau, A. Delhumeau, K. Renaudin, S. Brouard, K. Bernardeau, I. Anegon, and C. Guillonneau. 2014. MHC-derived allopeptide activates TCR-biased CD8+ Tregs and suppresses organ rejection. J. Clin. Invest. 124:2497–2512. doi:10.1172/JCI71533.

Raposo, A.A.S.F., P. Rosmaninho, B. Moleirinho, A.R.M. Almeida, and A.E. Sousa. 2026. Human naive regulatory CD4 T-cell identity: Transcriptional and chromatin determinants. PNAS Nexus. 5:pgag386. doi:10.1093/pnasnexus/pgag386.

Raposo, A.A.S.F., P. Rosmaninho, S.L. Silva, S. Paço, M.E. Brazão, A. Godinho-Santos, Y. Tokunaga-Mizoro, H. Nunes-Cabaço, A. Serra-Caetano, A.R.M. Almeida, and A.E. Sousa. 2024. Decoding mutational hotspots in human disease through the gene modules governing thymic regulatory T cells. Front. Immunol. 15:1458581. doi:10.3389/fimmu.2024.1458581.

Robb, R.J., K.E. Lineburg, R.D. Kuns, Y.A. Wilson, N.C. Raffelt, S.D. Olver, A. Varelias, K.A. Alexander, B.E. Teal, T. Sparwasser, G.J. Hammerling, K.A. Markey, M. Koyama, A.D. Clouston, C.R. Engwerda, G.R. Hill, and K.P.A. MacDonald. 2012. Identification and expansion of highly suppressive CD8+FoxP3+ regulatory T cells after experimental allogeneic bone marrow transplantation. Blood. 119:5898–5908. doi:10.1182/blood-2011-12-396119.

Santamaria, J.C., A. Borelli, and M. Irla. 2021. Regulatory T Cell Heterogeneity in the Thymus: Impact on Their Functional Activities. Front. Immunol. 12:643153. doi:10.3389/fimmu.2021.643153.

Vuddamalay, Y., and J.P.M. Van Meerwijk. 2017. CD28− and CD28lowCD8+ Regulatory T Cells: Of Mice and Men. Front. Immunol. 8. doi:10.3389/fimmu.2017.00031.

Wang, N., R. Wu, D. Tang, and R. Kang. 2021. The BET family in immunity and disease. Sig Transduct Target Ther. 6:23. doi:10.1038/s41392-020-00384-4.

Whyte, C.E., K. Singh, O.T. Burton, M. Aloulou, L. Kouser, R.V. Veiga, A. Dashwood, H. Okkenhaug, S. Benadda, A. Moudra, O. Bricard, S. Lienart, P. Bielefeld, C.P. Roca, F.J. Naranjo-Galindo, F. Lombard-Vadnais, S. Junius, D. Bending, M. Ono, T. Hochepied, T.Y.F. Halim, S. Schlenner, S. Lesage, J. Dooley, and A. Liston. 2022. Context-dependent effects of IL-2 rewire immunity into distinct cellular circuits. Journal of Experimental Medicine. 219:e20212391. doi:10.1084/jem.20212391.

Xie, L., P. Dong, Y. Qi, T.-H.S. Hsieh, B.P. English, S. Jung, X. Chen, M. De Marzio, R. Casellas, H.Y. Chang, B. Zhang, R. Tjian, and Z. Liu. 2022. BRD2 compartmentalizes the accessible genome. Nat Genet. 54:481–491. doi:10.1038/s41588-022-01044-9.

Yayon, N., V.R. Kedlian, L. Boehme, C. Suo, B.T. Wachter, R.T. Beuschel, O. Amsalem, K. Polanski, S. Koplev, E. Tuck, E. Dann, J. Van Hulle, S. Perera, T. Putteman, A.V. Predeus, M. Dabrowska, L. Richardson, C. Tudor, A.Y. Kreins, J. Engelbert, E. Stephenson, V. Kleshchevnikov, F. De Rita, D. Crossland, M. Bosticardo, F. Pala, E. Prigmore, N.-J. Chipampe, M. Prete, L. Fei, K. To, R.A. Barker, X. He, F. Van Nieuwerburgh, O.A. Bayraktar, M. Patel, E.G. Davies, M.A. Haniffa, V. Uhlmann, L.D. Notarangelo, R.N. Germain, A.J. Radtke, J.C. Marioni, T. Taghon, and S.A. Teichmann. 2024. A spatial human thymus cell atlas mapped to a continuous tissue axis. Nature. 635:708–718. doi:10.1038/s41586-024-07944-6.

Zheng, B., R. Qiu, S. Gold, M. Iwanaszko, Y. Aoi, B.C. Howard, M. Das, and A. Shilatifard. 2026. BRD2 bridges TFIID and MOF-H4K16ac-containing nucleosomes to promote transcriptional initiation. Molecular Cell. 86:273–288.e6. doi:10.1016/j.molcel.2025.12.010.

Zheng, J., Y. Liu, Y. Liu, M. Liu, Z. Xiang, K.-T. Lam, D.B. Lewis, Y.-L. Lau, and W. Tu. 2013. Human CD8^+^ Regulatory T Cells Inhibit GVHD and Preserve General Immunity in Humanized Mice. Sci. Transl. Med. 5. doi:10.1126/scitranslmed.3004943.

