## Supplementary tables and figures for "Regulatory CD8 T cells express CD103 and are governed by the epigenetic reader BRD2 in the human thymus"


**Runing title:** Human Thymic FOXP3+ CD8 Treg


***Correspondence:**

Ana Espada de Sousa, MD, PhD

Gulbenkian Institute for Molecular Medicine,

Faculdade de Medicina da Universidade de Lisboa,

Av. Professor Egas Moniz, 1649-035 Lisboa, Portugal

ana.e.sousa@gimm.pt ; asousa@medicina.ulisboa.pt

ORCID: 0000-0002-4618-9799

#### *Supplementary Tables*

**Table. S1. *Epidemiological data and experimental information of the thymic samples***

**Table. S2. *Antibodies used in flow cytometry for the combined analysis of panel A and B***

**Table. S3. *Antibodies used in panel C for flow cytometry***

**Table. S4. *Antibodies used in flow cytometry for the combined analysis of panel D and E***

**Table. S5. *Software and algorithms used for data analysis***

#### *Supplementary Figures*

**Fig. S1. *Unsupervised analysis of CD103 expressing thymocytes and CD8SP in the human thymus.***

**Fig. S2. *Unsupervised analysis of Foxp3+ and/or CD25+ human thymocytes.***

**Fig. S3. *ATAC-seq analytical workflow and perturbation assay with BRD2 inhibitor***.

#### *Supporting Data Files*

**Data file S1. *ROCs*** (Regions of Open Chromatin detected in the DP Treg, CD8 Treg, CD8 Tconv, CD4 Treg, and CD4 Tconv subsets, and the standardized ROC gene annotation related to Fig. 4)

**Data file S2. *ROC counts per sample*** (ATAC-seq raw count per sample in each standardized ROC, related to Fig. 4)

**Data file S3. *CD8SP Treg specific*** (ROCs specific to CD8SP Treg, with Transcription Factor Binding Sites for genes expressed in this population and respective binding scores/occupancy, related to Fig. 4)

**Table S1. Epidemiological data and experimental information of the thymic samples**

| Thymus ID | Sex at birth | Age (months) | Peripheral blood | Analysis | Previous publication |
|---|---|---|---|---|---|
| T01 | Male | 8 | No | Flow cytometry: Panels A+B | Moleirinho, B., M. Paulo-Pedro, N.C. Martins, E. Jelagat, E. Conti, T.R. Velho, M. Abecasis, R. Anjos, A.R.M. Almeida, and A.E. Sousa. 2025. A backbone-based flow cytometry approach to decipher regulatory T cell trajectories in the human thymus. *Front.Immunol.* 16:1553535 doi:10.3389/fimmu.2025.1553535. |
| T02 | Male | 8 | No | | |
| T03 | Male | 8 | No | | |
| T04 | Male | 12 | No | Flow cytometry: Panel C | No |
| T05 | Female | 42 | No | | |
| T06 | Male | 5 | No | | |
| T07 | Male | 1.25 | B07 | Flow cytometry: Panels D+E;<br>Perturbation assay | |
| T08 | Male | 1.5 | B08 | | |
| T09 | Male | 9.5 | B09 | | |
| T10 | Male | 24 | No | ATAC-seq: DP Treg, CD8SP Treg and CD8SP Tconv | |
| T11 | Female | 27 | No | | |
| T12 | Female | 15 | No | | |
| T13 | Male | 9 | No | ATAC-seq: CD4SP Treg and CD4SP Tconv | Raposo, A.A.S.F., P. Rosmaninho, B. Moleirinho, A.R.M. Almeida, and A.E. Sousa. 2026. Human naive regulatory CD4 T-cell identity: Transcriptional and chromatin determinants. PNAS Nexus. 5:pgag386. doi:10.1093/pnasnexus/pgag386.<br><br>Raposo, A.A.S.F., P. Rosmaninho, S.L. Silva, S. Paço, M.E. Brazão, A. Godinho-Santos, Y. Tokunaga-Mizoro, H. Nunes-Cabaço, A. Serra-Caetano, A.R.M. Almeida, and A.E. Sousa. 2024. Decoding mutational hotspots in human disease through the gene modules governing thymic regulatory T cells. Front. Immunol. 15:1458581. doi:10.3389/fimmu.2024.1458581. |
| T14 | Female | 6 | No | | |
| T15 | Male | 1 | No | | |

**Table S2. Antibodies used in flow cytometry for the combined analysis of panel A and B**

| Antigen | Clone | Fluorophore | Source | Role |
| --- | --- | --- | --- | --- |
| CCR4 | 1G1 | BV750 | BD | Panel B |
| CCR6 | R6H1 | PE-Cy7 | eBioscience | Panel B |
| CD103 | Ber-ACT8 | APC | BioLegend | Backbone |
| CD11c | 3.9 | BV421 | BioLegend | Lineage |
| CD123 | 6H6 | BV421 | BioLegend | Lineage |
| CD127 | HIL-7R-M21 | BV711 | BD | Panel A |
| CD127 | A019D5 | Alexa Fluor 700 | BioLegend | Panel B |
| CD14 | HCD14 | BV421 | BioLegend | Lineage |
| CD16 | B73.1 | BV421 | BioLegend | Lineage |
| CD19 | HIB19 | BV421 | BioLegend | Lineage |
| CD1a | HI149 | APC-Fire 750 | BioLegend | Backbone |
| CD21 | B-ly4 | BV711 | BD | Panel B |
| CD25 | BC96 | PE-Cy5 | BioLegend | Backbone |
| CD27 | O323 | FITC | Invitrogen | Panel A |
| CD27 | O323 | PerCP-eFluor 710 | eBioscience | Panel B |
| CD278 (ICOS) | C398.4A | Alexa Fluor 700 | BioLegend | Panel A |
| CD3 | SK7 | APC-Fire 810 | BioLegend | Backbone |
| CD31 | WM59 | BV785 | BioLegend | Backbone |
| CD4 | SK3 | BV480 | BD | Backbone |
| CD45RA | HI100 | BV650 | BioLegend | Backbone |
| CD45RO | UCHL1 | BV570 | BioLegend | Backbone |
| CD54 (ICAM-1) | HA58 | PE-Dazzle 594 | BioLegend | Backbone |
| CD69 | FN50 | Spark NIR 685 | BioLegend | Backbone |
| CD8α | RPA-T8 | BV605 | BioLegend | Backbone |
| CX3CR1 | 2A9-1 | PerCP-eFluor 710 | BioLegend | Panel A |
| CXCR3 | G025H7 | PE-Fire 810 | BioLegend | Backbone |
| EOMES | WD1928 | PE | BioLegend | Panel A |
| FOXP3 | PCH101 | eFluor 450 | eBioscience | Backbone |
| HLA-ABC | W6/32 | FITC | BioLegend | Panel B |
| HLA-DR | L243 | Spark Violet 538 | BioLegend | Panel A |
| Ki-67 | B56 | PerCP-Cy5.5 | Invitrogen | Backbone |
| Live/Dead | NA | Zombie Aqua | BioLegend | Viability |
| RUNX3 | R3-5G4 | eFluor 660 | eBioscience | Panel A |
| PTK7 | CCK-4 | PE1 | Miltenyi Biotec | Panel B |
| T-bet | eBio4B10 | PE-Cy7 | eBioscience | Panel A |
| TCRγδ | B1 | BV421 | BioLegend | Lineage |

**Table S3. Antibodies used in panel C for flow cytometry**

| Antigen | Clone | Fluorophore | Source |
| --- | --- | --- | --- |
| CD103 | Ber-ACT8 | APC | BioLegend |
| CD127 | HIL-7R-M21 | BV711 | BD |
| CD1a | HI149 | APC-Fire 750 | BioLegend |
| CD25 | BC96 | PE-Cy5 | BioLegend |
| CD3 | SK7 | APC-Fire 810 | BioLegend |
| CD39 | eBioA1 | PerCP-eFluor 710 | Invitrogen |
| CD4 | SK3 | BV480 | BD |
| CD45RA | HI100 | BV650 | BioLegend |
| CD61 | VI-PL2 | PE-Cy7 | BioLegend |
| CD69 | FN50 | Spark NIR 685 | BioLegend |
| CD73 | AD2 | Spark Blue 550 | BioLegend |
| CD8α | RPA-T8 | BV605 | BioLegend |
| CD95 | DX2 | BV785 | BioLegend |
| CTLA-4 | BN13 | PE-Fire 744 | BioLegend |
| CXCR3 | G025H7 | PE-Fire 810 | BioLegend |
| FOXP3 | PCH101 | eFluor 450 | eBioscience |
| Granzyme A | CB9 | Alexa Fluor 700 | BioLegend |
| Granzyme B | QA18A28 | BV750 | BioLegend |
| Granzyme K | GM26E7 | Alexa Fluor 647 | BioLegend |
| Helios | 22F6 | PE- Dazzle 594 | BioLegend |
| ITGFB7 | FIB504 | PE | Invitrogen |
| Ki-67 | B56 | PerCP-Cy5.5 | Invitrogen |
| Live/Dead | NA | Zombie Aqua | BioLegend |
| PD-1 | EH12.2H7 | BV570 | BioLegend |
| Perforin | δG9 | FITC | BD |
| TCRγδ | B1 | BV421 | BioLegend |

### Table S4. Antibodies used in flow cytometry for the combined analysis of panel D and E

| Antigen | Clone | Fluorophore | Source | Role |
|---|---|---|---|---|
| Bcl-2 | 124 | FITC | Dako | Panel D |
| CCR6 | G034E3 | BV750 | BioLegend | Panel E |
| CCR7 | G043H7 | BV711 | BioLegend | Panel E |
| CD103 | Ber-ACT8 | APC | BioLegend | Backbone |
| CD11c | 3.9 | BV421 | BioLegend | Lineage |
| CD123 | 6H6 | BV421 | BioLegend | Lineage |
| CD127 | HIL-7R-M21 | BV711 | BD | Panel D |
| CD127 | A019D5 | Alexa Fluor 700 | BioLegend | Panel E |
| CD14 | HCD14 | BV421 | BioLegend | Lineage |
| CD16 | B73.1 | BV421 | BioLegend | Lineage |
| CD19 | HIB19 | BV421 | BioLegend | Lineage |
| CD1a | HI149 | APC-Fire 750 | BioLegend | Backbone |
| CD25 | BC96 | PE-Cy5 | BioLegend | Backbone |
| CD27 | O323 | PerCP-eFluor 710 | eBioscience | Panel E |
| CD28 | CD28.2 | PE-Cy7 | eBioscience | Panel E |
| CD3 | SK7 | APC-Fire 810 | BioLegend | Backbone |
| CD31 | WM59 | FITC | BioLegend | Panel E |
| CD38 | S17015A | PE-Fire 700 | BioLegend | Panel E |
| CD39 | eBioA1 | PerCP-eFluor 710 | Invitrogen | Panel D |
| CD4 | SK3 | BV480 | BD | Backbone |
| CD45RA | HI100 | BV650 | BioLegend | Backbone |
| CD45RO | UCHL1 | BV570 | BioLegend | Panel E |
| CD69 | FN50 | Spark NIR 685 | BioLegend | Backbone |
| CD73 | AD2 | Spark Blue 550 | BioLegend | Panel D |
| CD8α | RPA-T8 | BV605 | BioLegend | Backbone |
| CD95 | DX2 | BV785 | BioLegend | Backbone |
| CTLA-4 | BN13 | PE-Fire 744 | BioLegend | Backbone |
| CXCR3 | G025H7 | PE-Fire 810 | BioLegend | Backbone |
| CXCR5 | J252D4 | PE-Dazzle 594 | BioLegend | Panel E |
| FOXP3 | PCH101 | eFluor 450 | eBioscience | Backbone |
| GLUT1 | 202915 | Alexa Fluor 700 | R&D Systems | Panel D |
| Granzyme B | QA18A28 | BV750 | BioLegend | Panel D |
| Helios (IKZF2) | 22F6 | PE-Dazzle 594 | BioLegend | Panel D |
| Ikaros (IKZF1) | 16B5C71 | Alexa Fluor 647 | BioLegend | Panel D |
| Ki-67 | B56 | PerCP-Cy5.5 | Invitrogen | Panel D |

**Table S4. Antibodies used in flow cytometry for the combined analysis of panel D and E (continuation)**

| Antigen | Clone | Fluorophore | Source | Role |
| --- | --- | --- | --- | --- |
| Live/Dead | NA | Zombie Aqua | BioLegend | Viability |
| RUNX3 | R3-5G4 | Alexa Fluor 647 | eBioscience | Panel E |
| PD-1 | EH12.2H7 | BV570 | BioLegend | Panel D |
| T-bet | eBio4B10 | PE-Cy7 | eBioscience | Panel D |
| TCF1 | 7F11A10 | PE | BioLegend | Panel D |
| TCRγδ | B1 | BV421 | BioLegend | Lineage |
| THPOK | 11H11A14 | PE | BioLegend | Panel E |

**Table S5. Software and algorithms used for data analysis**

| Software / Package | Version | Source | Identifier |
|---|---|---|---|
| FastQC | 0.12.0 | Babraham Institute | https://www.bioinformatics.babraham.ac.uk/projects/fastqc/ |
| Bowtie2 | 2.5.4 | Sourceforge;<br>doi: 10.1093/bioinformatics/bty648;<br>doi: 10.1038/nmeth.1923 | https://bowtie-bio.sourceforge.net/bowtie2/index.shtml |
| MACS2 | 2.2.9.1 | PyPI;<br>doi: 0.1186/gb-2008-9-9-r137 | https://pypi.org/project/MACS2/ |
| BAMscale | 0.0.9 | doi:10.1186/s13072-020-00343-x | https://github.com/NLM-DIR/BAMscale/releases |
| PeakAnalyzer | - | doi:10.1186/1471-2105-11-415 | https://pmc.ncbi.nlm.nih.gov/articles/PMC2923140/ |
| SpectroFlo | 3.2.1 | Cytek Biosciences | https://cytekbio.com/pages/spectro-flo |
| FlowJo | 10.8.1 | BD Biosciences | https://www.flowjo.com/solutions/flowjo |
| GraphPad Prism | 8.4.3 | GraphPad | https://www.graphpad.com/scientific-software/prism/ |
| R | 4.3.3 | R Core Team | https://www.r-project.org/ |
| edgeR | 4.8.2 | doi:10.1093/nar/gkaf018 | https://bioconductor.org/packages/edgeR |
| limma | 3.66.0 | doi:10.1093/nar/gkv007 | https://bioconductor.org/packages/limma |
| biomaRt | 2.66.2 | doi:10.1038/nprot.2009.97;<br>doi:10.1093/bioinformatics/bti525 | https://bioconductor.org/packages/biomaRt |
| BEDTools | 2.31.1 | doi: 10.1093/bioinformatics/btq033 | https://github.com/arq5x/bedtools2 |
| WebGestaltR | 0.4.6 | doi: 10.1093/nar/gkae456 | https://github.com/bzhanglab/WebGestaltR |
| JASPAR2024 | 0.99.7 | ELIXIR Norway;<br>doi: 10.1093/nar/gkad1059 | https://jaspar.elixir.no/ |
| TOBIAS | 0.12.6 | doi: 0.1038/s41467-020-18035-1 | https://github.com/loosolab/TOBIAS |
| genomation | 1.44.0 | doi: 10.1093/bioinformatics/btu775 | https://bioconductor.org/packages/genomation |
| Bioconductor | 3.20 | Bioconductor | https://www.bioconductor.org/ |
| flowCore | 2.14.2 | doi: 0.1186/1471-2105-10-106 | https://bioconductor.org/packages/flowCore |
| FlowVS | 1.34.0 | doi: 10.1186/s12859-016-1083-9 | https://bioconductor.org/packages/flowVS |
| flowAI | 1.32.0 | doi: 10.1093/bioinformatics/btw191 | https://bioconductor.org/packages/flowAI |
| flowStats | 4.14.1 | doi: 10.18129/B9.bioc.flowStats | https://bioconductor.org/packages/flowStats |
| harmony | 2.0.2 | https://doi.org/10.1038/s41592-019-0619-0 | https://cran.r-project.org/package=harmony |
| uwot | 0.1.16 | doi:10.48550/arXiv.1802.03426; | https://cran.r-project.org/package=uwot |
| CATALYST | 1.30.2 | doi:10.1016/j.cels.2018.02.010;<br>doi:10.12688/f1000research.11622.3;<br>doi:10.12688/f1000research.26073.2 | https://bioconductor.org/packages/CATALYST |
| FlowSOM | 2.14.0 | https://doi.org/10.1002/cyto.a.22625 | https://bioconductor.org/packages/FlowSOM |
| SingleCellExperiment | 1.28.1 | https://doi.org/10.1038/s41592-019-0654-x | https://bioconductor.org/packages/SingleCellExperiment |

#### Table S5. Software and algorithms used for data analysis (continuation)

| Software / Package | Version | Source | Identifier |
| --- | --- | --- | --- |
| FlowCT | 1.0.0 | https://doi.org/10.1182/bloodadvances.2021005198 | https://github.com/paiva-s-lab/FlowCT |
| clustree | 0.5.1 | doi:10.1093/gigascience/giy083 | https://cran.r-project.org/package=clustree |
| pheatmap | 1.0.12 | doi: 10.32614/CRAN.package.pheatmap | https://CRAN.R-project.org/package=pheatmap |
| ggplot2 | 3.5.2 | Wickham H (2016). *ggplot2: Elegant Graphics for Data Analysis*. Springer-Verlag New York. ISBN 978-3-319-24277-4 | https://cran.r-project.org/package=ggplot2 |
| Seurat | 5.4.0 | doi:10.1186/s13072-020-00343-x | https://github.com/satijalab/seurat |

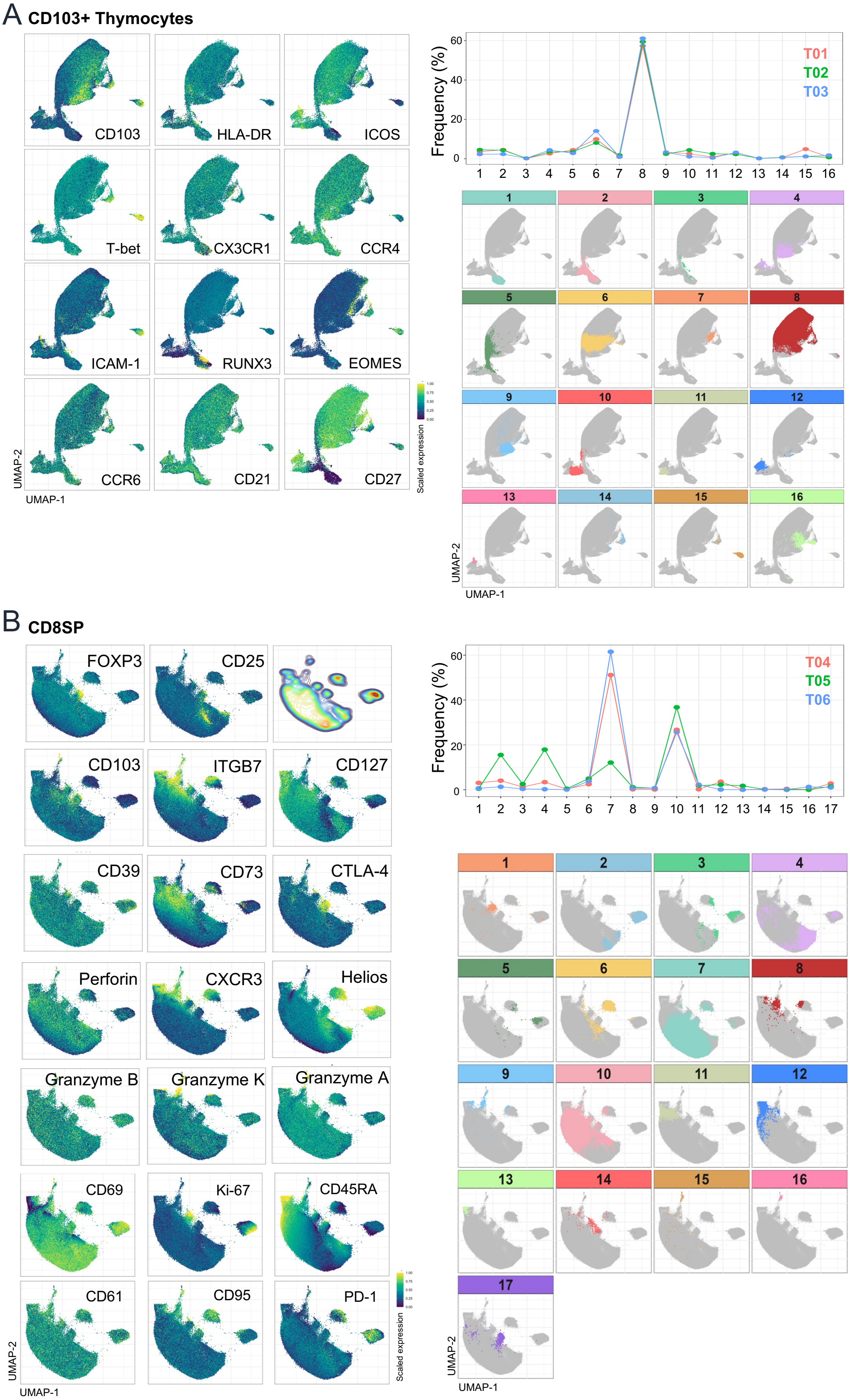


**Fig. S1.** ***Unsupervised analysis of CD103 expressing thymocytes and CD8SP in the human thymus.*** **A-B.** UMAPs display the expression levels of the indicated markers (*left*), the relative frequency of all identified clusters (*top right*), and the projection of these clusters on the UMAP for CD103+ gated thymocytes **(A**; thymuses T01-T03; related to Fig. 1A-1C**)** and CD8SP gated thymocytes **(B**; thymuses T04-T06; related to Fig. 1D and 1E**).**

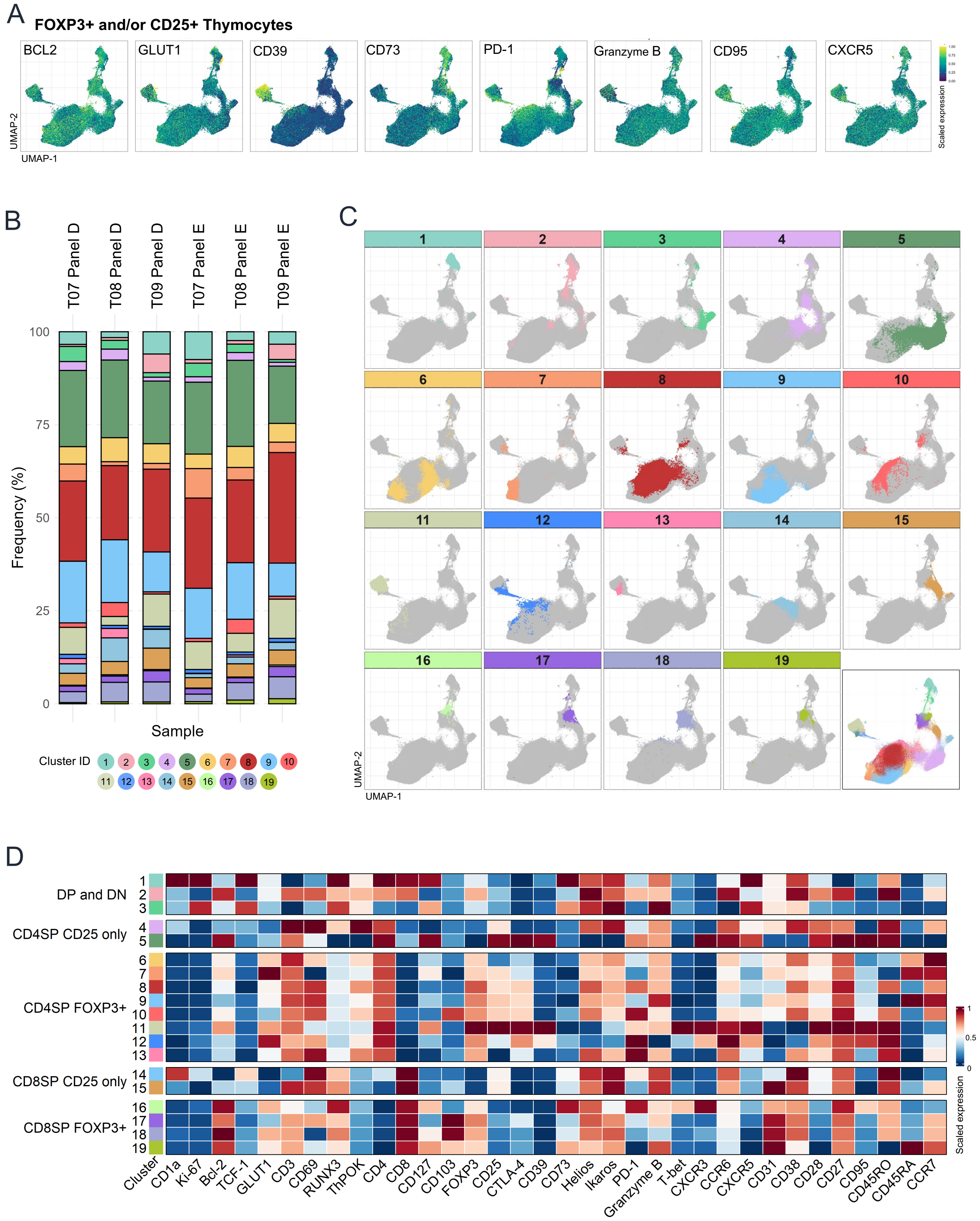



**Fig. S2.** ***Unsupervised analysis of Foxp3+ and/or CD25+ human thymocytes.*** **A.** UMAPs display the expression levels of the remaining markers not included in Fig. 2A. **B.** Clusters were generated using the backbone markers, shared between the staining panels D and E, and stacked bar plot shows the mean frequency of the distribution of the identified clusters within the thymus samples and the respective panel indicated on the top. **C.** UMAPs showing the projection of the identified clusters. **D.** Heatmap of the mean expression of the markers of the combined analysis of panels D and E within the clusters; clusters were grouped and annotated to facilitate interpretation. (thymuses T07-T09; related to Fig. 2)

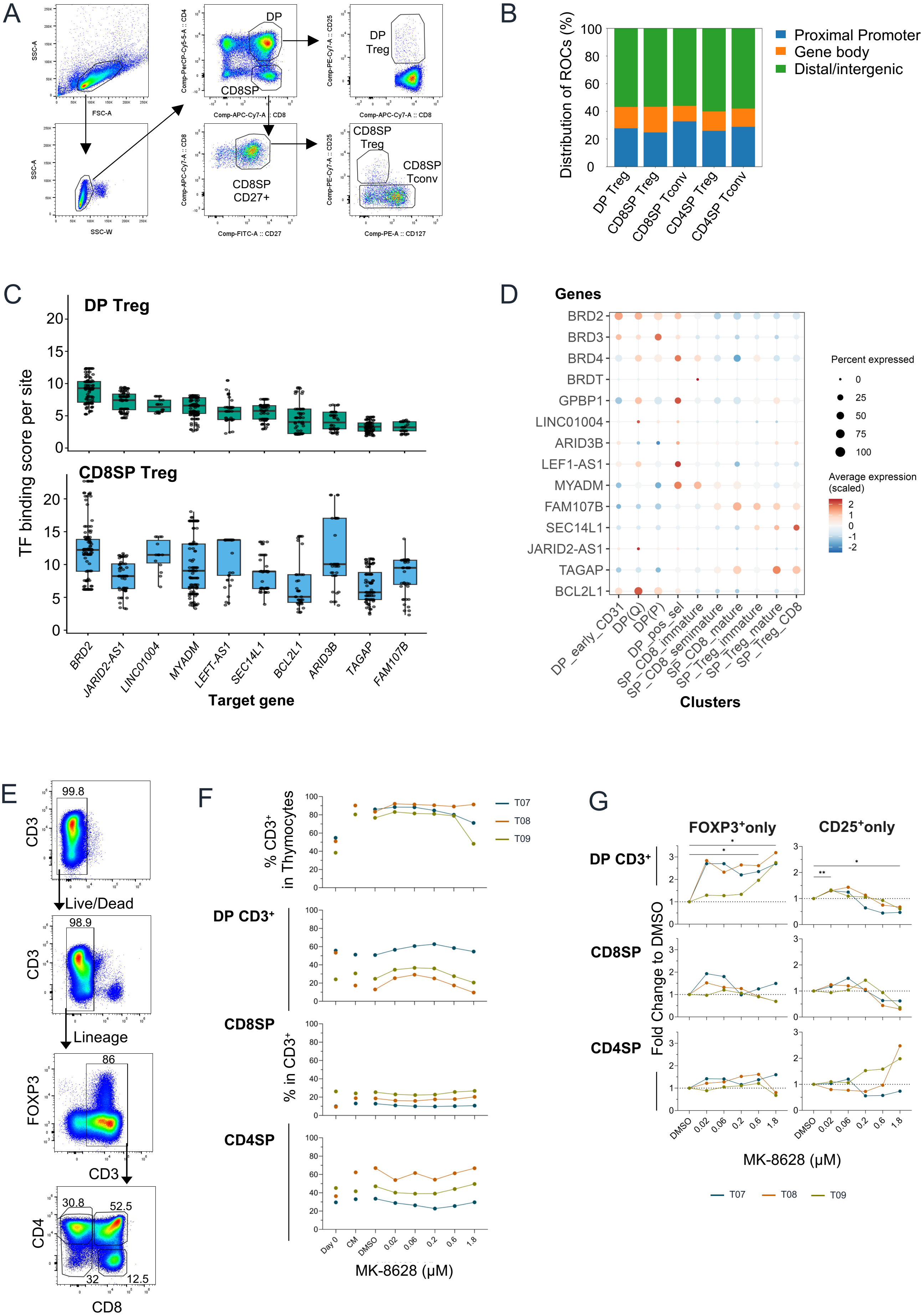

A
SSC-A
FSC-A
SSC-A
SSC-W
Comp-PerCP-Cy5-5-A :: CD4
DP
CD8SP
Comp-APC-Cy7-A :: CD8
Comp-PE-Cy7-A :: CD25
DP Treg
Comp-APC-Cy7-A :: CD8
Comp-APC-Cy7-A :: CD8
CD8SP CD27+
Comp-FITC-A :: CD27
Comp-PE-Cy7-A :: CD25
CD8SP Treg
CD8SP Tconv
Comp-PE-A :: CD127
B
Distribution of ROCs (%)
100
80
60
40
20
0
DP Treg
CD8SP Treg
CD8SP Tconv
CD4SP Treg
CD4SP Tconv
Proximal Promoter
Gene body
Distal/intergenic
C
TF binding score per site
DP Treg
20
15
10
5
0
CD8SP Treg
20
15
10
5
0
BRD2
JARID2-AS1
LINC01004
MYADM
LEFT-AS1
SEC14L1
BCL2L1
ARID3B
TAGAP
FAM107B
Target gene
D
Genes
BRD2
BRD3
BRD4
BRDT
GPBP1
LINC01004
ARID3B
LEF1-AS1
MYADM
FAM107B
SEC14L1
JARID2-AS1
TAGAP
BCL2L1
DP_early_CD31
DP(Q)
DP(P)
DP_pos_sel
SP_CD8_immature
SP_CD8_semimature
SP_CD8_mature
SP_Treg_immature
SP_Treg_mature
SP_Treg_CD8
Clusters
Percent expressed
0
25
50
75
100
Average expression (scaled)
2
1
0
-1
-2
E
CD3
99.8
Live/Dead
CD3
98.9
Lineage
FOXP3
86
CD3
CD4
30.8
52.5
32
12.5
CD8
F
% $CD3^+$ in Thymocytes
100
80
60
40
20
0
T07
T08
T09
DP $CD3^+$
100
80
60
40
20
0
CD8SP
% in $CD3^+$
100
80
60
40
20
0
CD4SP
100
80
60
40
20
0
Day 0
CM
DMSO
0.02
0.06
0.2
0.6
1.8
MK-8628 (µM)
G
$FOXP3^+$ only
$CD25^+$ only
Fold Change to DMSO
DP $CD3^+$
*
*
3
2
1
0
**
*
3
2
1
0
CD8SP
3
2
1
0
3
2
1
0
CD4SP
3
2
1
0
3
2
1
0
DMSO
0.02
0.06
0.2
0.6
1.8
DMSO
0.02
0.06
0.2
0.6
1.8
MK-8628 (µM)
T07
T08
T09
